# The FHA-domain kinase Cds1 couples replication stress to infection-related development in the blast fungus *Magnaporthe oryzae*

**DOI:** 10.64898/2026.12.10.772632

**Authors:** Marina Urra, Neftaly Cruz-Mireles, Ane Fagoaga-Izquierdo, Xabier Guruceaga, Sanne G. M. Janssen, Nicholas J. Talbot, Inigo Barrio-Hernandez, Frank L.H. Menke, Miriam Osés-Ruiz

**Affiliations:** IMAB, Public University of Navarre (UPNA), Campus Arrosadia, Pamplona, Navarra 31006, Spain; The Sainsbury Laboratory, University of East Anglia, Norwich Research Park, Norwich NR4 7UH, UK; Instituto de Agrobiotecnología, Consejo Superior de Investigaciones Científicas (IdAB-CSIC)-Gobierno de Navarra, Mutilva, Navarra, Spain

## Abstract

How genome surveillance coordinates fungal infection-related development with DNA replication is poorly understood. In the rice blast fungus *Magnaporthe oryzae*, appressorium development, essential for host penetration, is coupled to DNA replication and involves a switch from polarised to isotropic growth, a single mitosis and conidial cell death. Replication stress blocks these transitions, producing hyperpolarised germlings that fail to form appressoria. Here we show the FHA-domain kinase Cds1 links replication stress to infection-related development. Phosphoproteomics revealed extensive Cds1-dependent phosphorylation: under replication stress, wild-type cells remodel phosphorylation linked to phosphoinositide biosynthesis, membrane trafficking, cytoskeletal organisation and autophagy, whereas *Δcds1* shifts towards transcriptional regulation. Among 32 candidate Cds1-regulated proteins, the NIMA-related kinase NimA undergoes Cds1-dependent phosphorylation associated with sustained polarised growth; without Cds1, germlings become isotropic despite impaired replication. Cds1 thus couples replication checkpoint signalling to cell polarity, revealing how genome surveillance governs divergent conidial cell fates during infection by a devastating pathogen.

## Introduction

Fungal pathogens are a major threat to global food security, accounting for 10-23% of crop losses every year^1^. Fungal infections require highly coordinated developmental transitions in which cells undergo changes in growth, polarity and organisation. Identifying the molecular mechanisms regulating infection-associated development will reveal new targets for disease control. One of the most devastating plant fungal diseases is rice blast, caused by the filamentous fungus *Magnaporthe oryzae,* and responsible for up to 30% of losses in rice production annually^2^.

The asexual spores of *M. oryzae*, called conidia, have three single-nucleated cells, the apical, middle and basal cells. Each cell acquires a distinct fate within a reproducible developmental programme that culminates in formation of a specialised infection structure called the appressorium. The appressorium is a highly pressurized structure that translates internal turgor pressure into mechanical force allowing rupture of the host cuticle for infection. Development of a functional appressorium requires specific, highly regulated cellular reprogramming, including a polarity switch from apical to isotropic growth at the germ tube tip, a single round of nuclear division in the apical conidial cell, and elimination of the remaining conidial cells by autophagy and ferroptosis^4,7,8^. DNA replication in the apical cell is central to this process, linking genome duplication to the ordered acquisition of cell fates. Disruption of DNA synthesis prevents these transitions and maintains germlings in a hyperpolarised, non-infectious state^4,9^. Defining the molecular processes that coordinate DNA replication status with fungal development is critical to understand how genome duplication regulates the developmental commitment to appressorium-mediated infection.

Replication stress triggers activation of the DNA damage response (DDR) through checkpoint kinases–Chk1/Chk2 in humans, and Rad53/Chk1 in budding yeast *Saccharomyces cerevisiae*^10^. Checkpoint kinases phosphorylate downstream effector proteins to stop development, arrest the cell cycle and activate DNA repair^10^, and in the context of *M. oryzae*, to restrain developmental progression^9^. The forkhead-associated (FHA)-domain-containing kinase Cds1 is a central DDR regulator in *M. oryzae* which inhibits appressorium development under replication stress^9^. The null mutant of *CDS1*, *Δcds1*, partially bypasses developmental inhibition imposed by hydroxyurea (HU), a DNA replication inhibitor, allowing formation of non-melanised appressoria^9^. However, how Cds1 coordinates replication status with the cellular events underlying appressorium development remains poorly understood.

In this study, we set out to define how Cds1 coordinates DNA replication progression with the spatial and temporal acquisition of cell fates during infection-associated development. We carried out comparative phosphoproteomics of the wild-type strain Guy11 and an isogenic Δ*cds1* mutant during the early stages of development in response to replication stress. We identified multiple Cds1-dependent phosphorylation events affecting proteins involved in infection-associated processes and identified 32 downstream proteins whose phosphorylation depends on Cds1. We specifically identified the Never in Mitosis A-related kinase (NEK) NimA as a novel component of the replication stress response that contributes to inhibition of isotropic expansion of the incipient infection cell, leading instead to hyperpolarised growth. These findings place NimA within a Cds1-dependent signalling branch that couples replication status to control of polarity. This study provides a molecular framework for coordinating the monitoring of genome duplication with the spatially and temporally ordered acquisition of cell fates that underpin infection-associated development in one of the world’s most devastating fungal pathogens.

## Results

### Replication stress irreversibly rewires infection-associated developmental fate through Cds1 kinase

In *M. oryzae*, appressorium morphogenesis requires completion of DNA replication in the nucleus of the apical cell of the three-celled germinating conidium. Following DNA replication, isotropic expansion of the germ tube occurs at its tip to differentiate a melanin pigmented, pressurised appressorium, which is coupled to mitosis and ferroptosis-mediated conidial cell death^4,8,9^. Replication stress blocks this developmental progression, resulting in hyperpolarised germlings unable to cause rice blast infection^4,9^. Although the DDR associated kinase Cds1 is essential for the response to replication stress, how it controls this developmental outcome remains unknown.

To determine which developmental processes Cds1 regulates during replication stress, we performed live-cell imaging to monitor cell cycle progression and cytoskeletal reorientation. We used the wild-type strain Guy11 and isogenic *Δcds1* null mutant expressing histone H1-tdTomato and Sep4-GFP to monitor nuclear dynamics and septin organisation during appressorium development, in the presence and absence of the DNA replication inhibitor HU. To quantify the polarity switch, we calculated the isotropic growth degree (IGD) as the mean of two orthogonal measurements of appressorium diameter (parallel and perpendicular to the germ tube axis), minus germ tube width (Extended Data Fig.1). We observed that, in absence of HU, Guy11 and *Δcds1* mutants develop melanised appressoria, with 7.3±0.8µm and 7.7±0.9µm IGDs respectively (*p*=0.0023) and contained one nucleus and intact toroidal septin rings, consistent with both strains developing functional appressoria (Fig. 1A-C; Extended Data Fig.1). In the presence of HU, Guy11 produced elongated germlings (IGD= 0.0±0.4µm) with three intact nuclei, indicating that mitosis and conidial cell death did not occur (Fig. 1A-C; Extended Data Fig.1). In the case of *Δcds1,* HU-treated spores also retained three intact nuclei within the spore, indicating a block in mitosis and conidial cell death, but underwent isotropic expansion as revealed by a significantly higher IGD compared to Guy11 (4.6±1.1µm; *Δcds1 vs.* Guy11 *p*<0.0001) (Fig. 1A-C). These findings provide evidence that Cds1 links DNA replication to the polarity switch, whereas mitosis and conidial cell death can proceed through Cds1-independent pathways.

**Figure 1.**
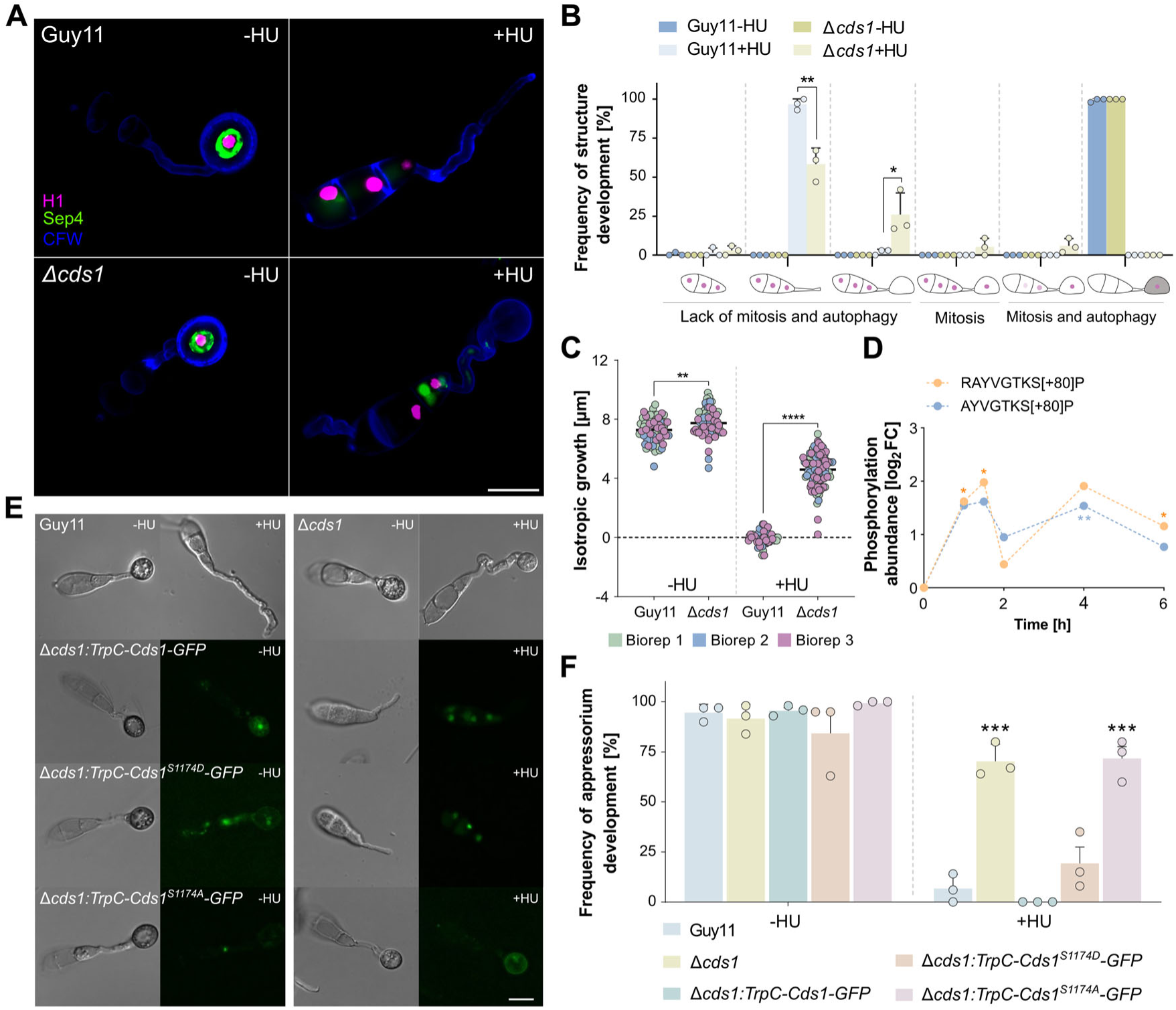
The DNA damage response associated kinase, Cds1, links the DNA replication checkpoint with polarisation. **A)** Micrographs to show the effect DNA replication inhibition in appressorium formation, mitosis, conidial cell death and cytoskeletal organisation in *M. oryzae*. Conidia of the wild-type strain Guy11 and Δ*cds1* null mutant, expressing H1-tdTomato (nuclear marker) and Sep4-GFP (septin ring organisation marker), were germinated onto hydrophobic glass in the presence or absence of 200mM HU, added at 1h and observed at 24h. Cell wall chitin was visualized using 1:10 dilution of Calcofluor White (CFW) staining (20% LED; 200ms exposure time). **B)** Bar chart to show frequency of appressorium formation, mitosis and conidial cell death in Guy11 and Δ*cds1* null mutant at 24h in the presence or absence of 200mM HU (added at 1h). Values represent the mean ± SD (n=3 bioreplicates; total structures=584; Unpaired Student’s t test; \**p<*0.05; \*\**p<*0.01). **C)** Dot plot to show isotropic growth degree of Guy11 and Δ*cds1* null mutant. Individual data points correspond to single structures, with horizontal lines and error bars indicating the mean ± SD (n=3 bioreplicates; total structures=298; Unpaired Student’s t test; \*\**p<*0.01; \*\*\*\**p<*0.0001). **D)** Scatter plot to show the temporal phosphorylation profile of Cds1 at S1174 during early stages of appressorium development at 0, 0.5, 1, 2, 4 and 6h^11^. **E)** Micrographs to show Cds1 S1174 phosphorylation functional validation in appressorium development at 24h in the presence or absence of 200mM HU (added at 1h) in Guy11, Δ*cds1* null mutant, the complemented strain Δ*cds1:TrpC-Cds1-GFP*, and Δ*cds1* null mutant expressing a phosphomimetic allele of Cds1 (Δ*cds1:TrpCp-Cds1^S1174D^-GFP*) and a phosphodead allele of Cds1 (Δ*cds1:TrpCp-Cds1^S1174A^-GFP*) (20% LED; 200ms exposure time). **F)** Bar chart to show frequency of appressorium formation in Guy11 and Δ*cds1* null mutant, Δ*cds1:TrpC-Cds1-GFP*, Δ*cds1:TrpCp-Cds1^S1174D^-GFP* and Δ*cds1:TrpCp-Cds1^S1174A^-GFP*. Values represent the mean ± SD (n=3 bioreplicates; total structures=1692; Unpaired Student’s t; \*\*\**p<*0.001). Scale bar, 10µm.

To determine how Cds1 regulates polarisation under replication stress, we investigated the role of Cds1 phosphorylation in response to HU. It was previously reported that Cds1 phosphorylation occurred at S1174 within the C-terminal coiled-coil region during conidial germination, with phosphorylation decreasing at 2h, concomitant with initiation of DNA replication (Fig. 1D)^9,11^. To determine whether S1174 Cds1 phosphorylation contributes to appressorium development inhibition under replication stress, we generated Cds1 alleles with serine-alanine substitutions (phosphodead) to prevent phosphorylation and serine-aspartate substitutions (phosphomimetic) to mimic phosphorylation. These were expressed in a *Δcds1* null mutant fused with green fluorescent (GFP) under control of a *TrpC* promoter. Spores of Guy11, the *Δcds1* null mutant, *Δcds1:TrpCp-Cds1-GFP* strain complemented with *CDS1* allele (Extended Data Fig.2), phosphomimetic *Δcds1:TrpCp-Cds1^S1174D^-GFP* mutant and phosphodead *Δcds1:TrpCp-Cds1^S1174A^-GFP* mutant were inoculated in the presence and absence of HU. We evaluated their ability to develop appressoria at 24h. In the presence of HU, we observed that whereas Guy11 and the phosphomimetic *Δcds1:TrpCp-Cds1^S1174D^-GFP* strain developed elongated germlings, the phosphodead *Δcds1:TrpCp-Cds1^S1174A^-GFP* strain partially bypassed the HU-induced developmental arrest and formed non-melanised appressoria, similar to the *Δcds1* mutant phenotype (Fig. 1E-F). These findings show that Cds1 phosphorylation at S1174 is key to the control of polarisation and appressorium development under replication stress, supporting a model in which Cds1 regulates the polarity branch of a broader signalling network through phosphorylation.

### Replication stress remodels the phosphorylation landscape of infection-associated development

To determine how Cds1-dependent signalling reshapes the phosphorylation landscape to selectively regulate polarity during replication stress, we carried out comparative phosphoproteomics of Guy11 and the *Δcds1* null mutant in the presence and absence of HU. Conidia were inoculated onto hydrophobic glass coverslips and treated with 200mM HU at 1h, and samples were collected at 30min, 1h and 3h following treatment (hereafter, these time points are referred to as 1.5h, 2h and 4h post inoculation, respectively) (Fig. 2A). Phosphoproteomes were analysed using data-dependent acquisition (DDA) and label-free MS1 quantification (LFQ), allowing resolution of the temporal dynamics of phosphorylation during replication stress and evaluation of the extent to which these events depend on Cds1. We were able to identify 6,044 phosphopeptides from 2,178 phosphoproteins in total (Fig. 2B; Supplementary Table 1). The majority of identified phosphopeptides contained a single phosphosite (86.1%), primarily at serine residues (82.7%), and less frequently at threonines (17.2%) (Fig. 2C). To identify differentially phosphorylated peptides in response to replication stress in Guy11 and Δ*cds1* null mutant, we determined the relative abundance at 1.5h, 2h and 4h compared to 1h (baseline) (*p*_adj_<0.05; abundance≥2-fold; abundance≤2-fold). In this way, we identified 2,414 phosphopeptides (1,347 phosphoproteins) which changed significantly during the time course compared to conidia (1h) (Fig. 2D; Extended Data Fig.3), which reflect a combination of changes in protein abundance and changes in phosphorylation of specific residues.

**Figure 2.**
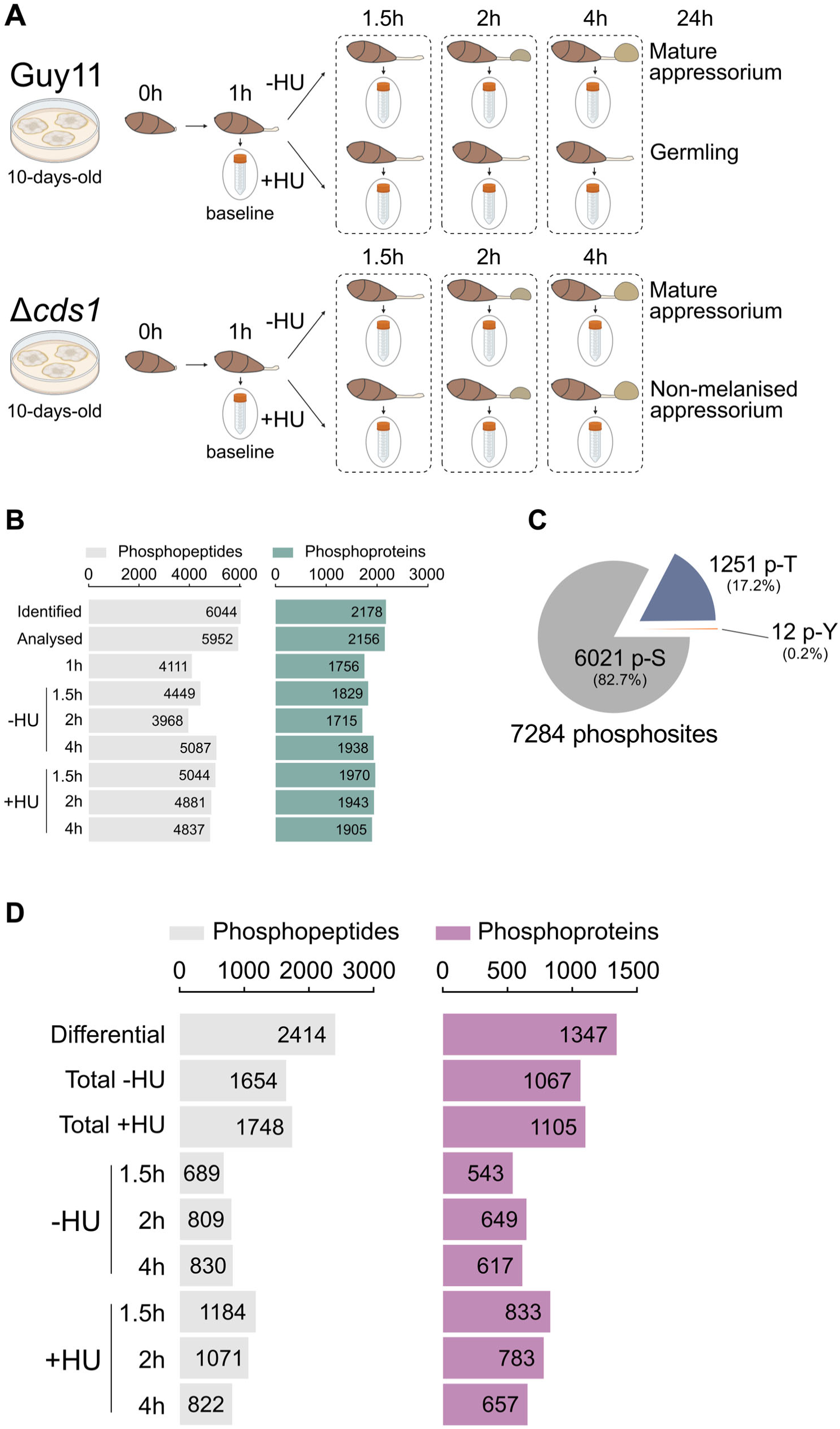
The phosphorylation landscape of the DNA replication checkpoint during appressorium development. **A)** Schematic representation of the phosphoproteomic approach deployed for quantitative analysis between Guy11 and Δ*cds1* null mutant. Conidia of Guy11 and Δ*cds1* null mutant were inoculated onto hydrophobic surfaces in the presence or absence of 200mM HU added at 1h and harvested at 1.5, 2 and 4h. **B)** Bar chart to show the number of identified and analysed phosphopeptides and phosphoproteins, illustrating time-point-specific subsets at 1.5, 2 and 4h in Guy11 and Δ*cds1* null mutant in the presence or absence of 200mM HU added at 1h. Analysed phosphopeptides were filtered for a phospho-site localization probability >0.75 and presence in at least one time point (1.5, 2 or 4h) in at least 2 independent biological replicates. **C)** Pie chart to show the distribution (% of total) of phosphorylated serine (p-S), threonine (p-T) and tyrosine (p-Y) residues, and total phosphosites analysed in the phosphoproteomic assay. **D)** Bar chart to show the number of differential phosphopeptides and phosphoproteins in Guy11 and Δ*cds1* null mutant in the presence or absence of 200mM HU added at 1h. Differentially regulated phosphopeptides were determined using empirical Bayes moderated t tests (Limma) with Benjamini-Hochberg FDR; *p*_adj_*<*0.05; log_2_FC<-1; log_2_FC>1; n=2 independent biological replicates.

To identify coordinated temporal phosphorylation responses during replication stress, we clustered phosphopeptides from Guy11 and *Δcds1* mutants ± HU based on their phosphorylation profiles. Clustering resolved eight clusters for which we performed Gene Ontology (GO) enrichment analysis to identify associated molecular functions, biological processes and cellular components (Extended Data Fig.4). The resulting clusters revealed distinct phosphorylation dynamics between Guy11 and *Δcds1* under both conditions, indicating that loss of Cds1 substantially reshapes the phosphoproteome. Consistent with this, PERMANOVA^12^ showed that genotype was the main factor explaining the separation of phosphopeptide profiles (*p*_adj_<0.05) (Extended Data Fig.4).

Based on this analysis, we clustered phosphopeptides according to their genotype in the presence and absence of replication stress and identified eight clusters (Fig. 3A; Supplementary Table 2). In Guy11, in the absence of replication stress, GO enrichment analysis revealed early remodelling of phospholipid biosynthesis and actin-associated processes (1.5h; clusters 8 and 1), but at later timepoints, enrichment associated with ER-Golgi trafficking system and bud neck functions was observed, consistent with processes involved in membrane trafficking, polarity establishment and septin-dependent organisation, all necessary for appressorium development (Fig. 3B; Supplementary Table 3). The phosphoprotein landscape was therefore clearly altered in the presence of replication stress, with early changes in phosphoprotein strongly associated with phosphatidylinositol phosphate (PIP) biosynthesis (1.5h; cluster 3), potentially reflecting a requirement for sustained phosphoinositide production to support actin organisation and vesicle trafficking at the germling tip. At later timepoints, during germling elongation (2-4h; cluster 5), the phosphoproteome was enriched in proteins associated with autophagy-related processes, including phagophore and autophagosome assembly, consistent with suppression of conidial cell death (Fig. 3B). The phosphoproteomic dynamics of the *Δcds1* mutant were different from those observed in Guy11, consistent with our previous analysis (Extended Data Fig.4). During early development, both untreated and HU-treated *Δcds1* samples showed enrichment for processes associated with mating projection tip formation (1.5h; cluster 5), but the phosphoproteome landscapes diverged from 2h onwards. In the absence of HU, autophagy-related processes, autophagosome assembly and macroautophagy, were enriched (2h; cluster 8), followed by cell-cycle-related processes (4h; cluster 1) (Fig. 3B). In the presence of HU, however, phosphoproteome changes were associated with transcriptional regulation, and specifically with transcription coregulator activity and sequence-specific DNA binding (Fig. 3B; Extended Data Fig.5). Thus, whereas Guy11 responds to replication stress by remodelling the phosphoproteome associated with membrane trafficking, cytoskeletal organisation and autophagy, the *Δcds1* mutant displays a shift towards transcriptional regulation.

**Figure 3.**
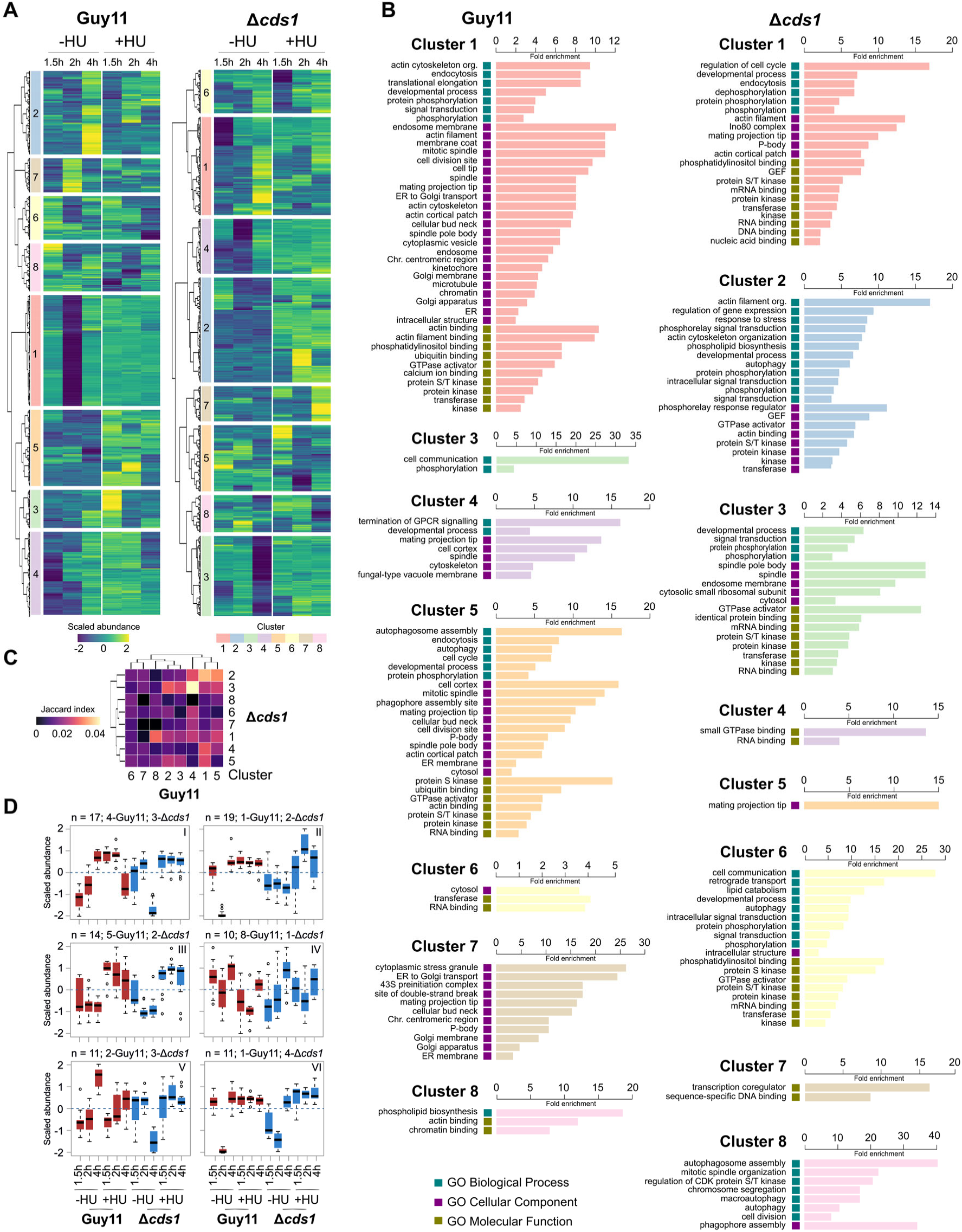
DNA replication stress re-models the phosphorylation landscape in *M. oryzae* during infection-related development. **A)** Heatmap to show hierarchical clustering of differentially phosphorylated peptides (*p*_adj_*<*0.05; log_2_FC<-1; log_2_FC>1) in Guy11 and Δ*cds1* null mutant. Rows represent individual phosphopeptides showing scaled abundance values at 1.5, 2 and 4h relative to baseline (1h). Rows were ordered by Euclidean hierarchical clustering and grouped into eight distinct clusters (Clusters 1-8). **B)** Bar chart to show the resulting Gene Ontology (GO) terms from the functional enrichment analysis for clusters (Clusters 1-8). Significantly enriched GO categories are grouped by Biological Process (GOBP), Cellular Component (GOCC) and Molecular Function (GOMF). Data represent the enrichment factor, only significant terms are coloured (*p*_adj_<0.05). **C)** Heatmap to show the overlap between phosphopeptide pairs across different clusters (Clusters 1-8) in Guy11 and Δ*cds1* null mutant. The Jaccard index is represented from purple (low index) to yellow (high index). **D)** Boxplot to show temporal profiles of scaled abundances of the top six phosphopeptide modules (overlap between phosphopeptide pairs across Clusters 1-8) at 1.5, 2 and 4h relative to baseline (1h) in Guy11 and Δ*cds1* null mutant, in the presence or absence of HU. The number of phosphopeptides and the corresponding cluster pairs are indicated for each module.

To determine the degree of overlap between clusters and to identify redistributed phosphopeptide populations between Guy11 and *Δcds1*, we calculated the Jaccard index for all pairwise comparisons between Guy11 and *Δcds1* clusters (Fig. 3C; Supplementary Table 4). We found phosphopeptides populations´ overlap for clusters 4-Guy11 *vs.* 3*-Δcds1*, 1-Guy11 *vs.* 2-*Δcds1*, 5-Guy11 *vs.* 2-*Δcds1*, 8-Guy11 *vs.* 1-*Δcds1*, 2-Guy11 *vs.* 3-*Δcds1* and 1-Guy11 *vs.* 4-*Δcds1*. We examined temporal abundance profiles of shared phosphopeptides between Jaccard-defined intersects to analyse how their temporal dynamics were altered in Guy11 and *Δcds1* under replication stress (Fig. 3D). Overlap analysis of clusters 1-Guy11 vs. 2-*Δcds1* (19 phosphopeptides intersected), 5-Guy11 vs. 2-*Δcds1* (14), and 1-Guy11 vs. 4-*Δcds1* (11) revealed only minor differences in scaled abundance, indicating largely conserved temporal dynamics (Fig. 3D; Supplementary Table 4). Overlap analysis identified three cluster pairs showing increased scaled abundance in *Δcds1* relative to Guy11 under HU: 4-Guy11 vs. 3-*Δcds1* (17) at 4h, 8-Guy11 vs. 1-*Δcds1* (10) at 1.5 and 2h, and 2-Guy11 vs. 3-*Δcds1* (11) throughout the time course (Fig. 3D; Supplementary Table 4). These intersected phosphopeptide groups were associated with proteins related to appressorium development and morphogenesis, such as DYRK-family kinase Yak1 (MGG_06399), involved in cAMP signalling and required for appressorium formation, which may link cAMP signalling to replication stress^13^. We also observed differences associated with transcriptional regulation and found the chromosome condensation-like protein Rcc1 (MGG_01670), involved in appressorium development^14^ and a Myb-like DNA-binding domain (PF00249) (MGG_02746) previously shown to be involved in DDR in breast cancer cells^15^. Two of the identified proteins were related to cell polarity and cytoskeletal organisation such as the Cro1/myosin-associated protein (PF11701) (MGG_03876) which may contribute to actin-dependent cellular organisation and polarized growth^16^ and the Rho GAP MoRga1 (MGG_04186), that localizes to septal pores and is required for correct appressorium formation^17^. Taken together these results reveal that during early stages of infection-related development changes in phosphoproteome landscape occur in Guy11 and Δ*cds1* mutant in the presence of replication stress, including remodelling of the phosphoproteome landscape associated with membrane trafficking, cytoskeletal organisation and autophagy in Guy11 and a shift towards transcriptional regulation in Δ*cds1*.

### Cds1 kinase controls polarity upon replication stress through a diverse set of proteins

Loss of Cds1 selectively releases the polarity switch that leads to appressorium development but leaves mitosis and conidial cell death blocked in response to replication stress. Therefore, we next sought to identify phosphorylation events underlying this Cds1-dependent developmental control. We filtered phosphorylation sites whose abundance increased in Guy11 in the presence of HU (2-fold; *p*_adj_<0.01) and did not change or decreased in Δ*cds1* mutants following HU treatment (2-fold; *p*_adj_<0.01) and identified 98 phosphopeptides (Fig. 4A). We first analysed whether the proteins associated with those phosphopeptides contained a nuclear localisation signal (NLS) (Fig. 4A). We also used two computational approaches to predict Cds1 kinase activity in all phosphorylated S/T residues within the peptides by identifying: i) a consensus phosphorylation motif compatible with Chk1/Chk2 specificity; and ii) a phosphorylation pattern overrepresented among the candidates (Fig. 4A). From the 98 proteins identified, 19 proteins contained a predicted NLS and 13 proteins harboured a consensus phosphorylation motif compatible with Chk1/Chk2 kinase specificity^18,19^, suggesting that these proteins may represent potential nuclear targets of Cds1. To assess whether Cds1-regulated phosphoproteins were preferentially connected to pathways relevant to *M. oryzae* development, we quantified the connectivity between candidate phosphorylated proteins and manually curated biological pathways by carrying out network analysis (Fig. 4C-D; Supplementary Table 5)^20,21^. The observed number of connections was compared with degree-preserving randomized networks (1000 rewired networks) to determine whether pathway connectivity exceeded those expected by chance. This analysis revealed seven pathways that showed significant connectivity to the candidate list including actin dynamics, autophagy, and the Mps1 MAP kinase signalling pathway, which is related to cell wall stress and necessary for appressorium development^22^, polarity, the RAM (Regulation of Ace2 and Morphogenesis) pathway involved in polarised growth and cell separation^23^, cell cycle control and F-BAR proteins (Fig. 4C-D). These likely represent functional modules that depend on Cds1 activity during replication stress.

**Figure 4.**
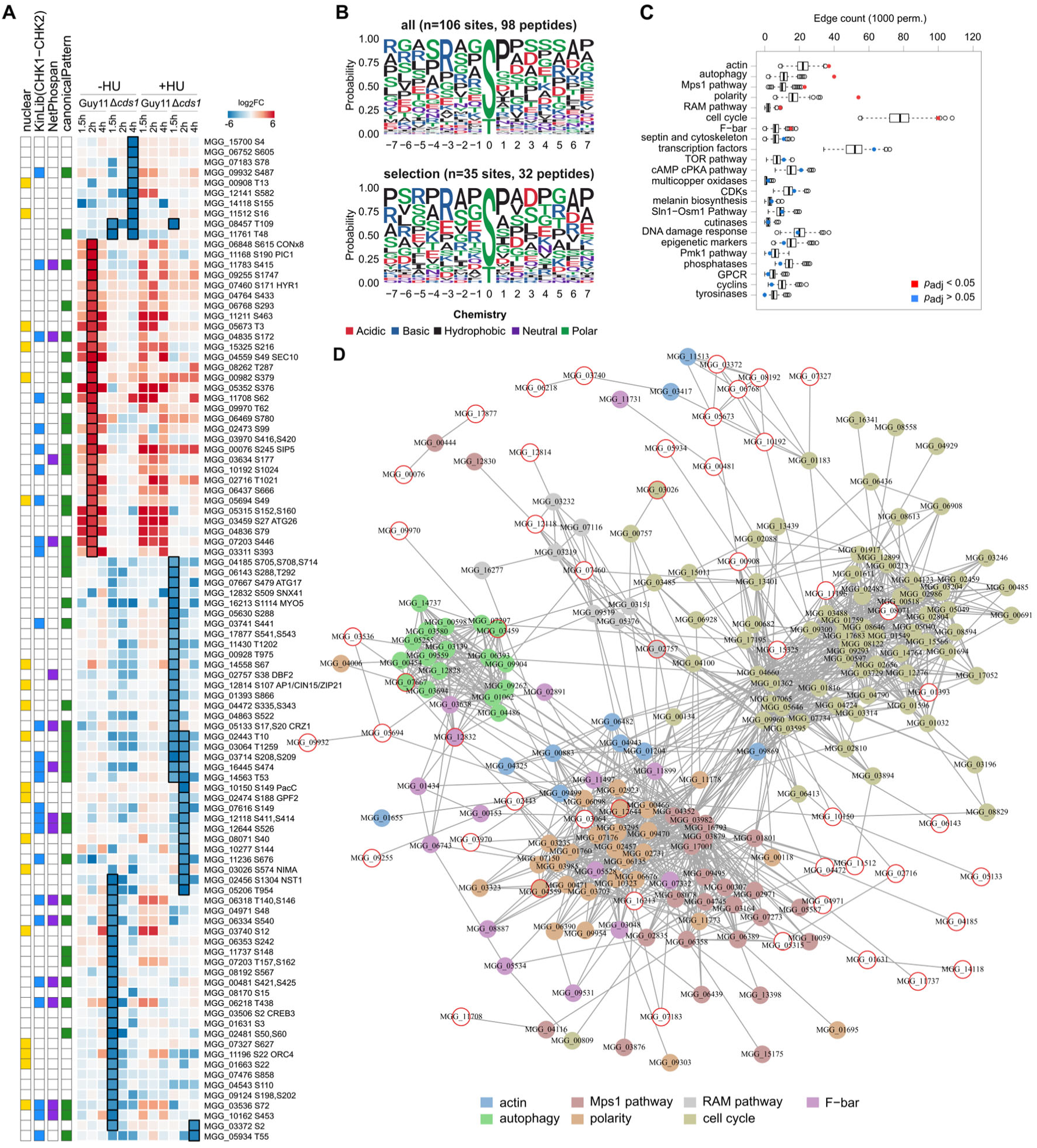
Identification of potential Cds1-regulated sites involved in appressorium-mediated infection by *M. oryzae* in the presence and absence of DNA replication stress. **A)** Heatmap to show phosphorylation abundances of differentially phosphorylated peptides corresponding to candidate direct and indirect target sites regulated by Cds1. Black-contoured squares indicate differentially regulated phosphopeptides (*p*_adj_*<*0.01; log_2_FC<-1; log_2_FC>1). Functional annotations (left bar squares) indicate the presence of nuclear localization signals based on Gene Ontology annotation (yellow), predicted CHK1/CHK2 consensus motifs derived from KinLib (blue) and NetPhospan (purple), and the Cds1 canonical recognition pattern characterised by arginine residues at −5, −3 or −2 relative to the phosphorylation site (green). Candidate Cds1 target sites were bioinformatically selected based on a Kinase Library percentile score>90 for CHK1 or CHK2 (human orthologs of Cds1) and a NetPhosPan probability score>0.5 for Cds1 kinase domain recognition (Pfam PF00069). **B)** Probability sequence LOGO of amino acid frequencies centred around phosphorylated residues (±7 positions) derived from the quantitative phosphoproteomics approach probability sequence LOGO generated from all 106 sites in 98 potential direct and indirect Cds1-regulated phosphopeptides identified (upper panel) and those resulted from the selected subset of 35 sites in 32 Cds1-dependent phosphopeptides that significantly decreased their phosphorylation abundance in the Δ*cds1* null mutant but remained unchanged in Guy11 (lower panel). Positional analysis revealed enrichment of arginine (R) at N-terminal positions, with proline (P) and acidic residues (D/E) flanking the most abundance phospho-site serine (S). The R at −3 is consistent with motifs targeted by DDR kinases^18,19^. Amino acid residues are colour-coded according to their physicochemical properties (acidic: red; basic: blue; hydrophobic: black; neutral: purple; polar: green). The height of the letters indicates the probability of occurrence at each position. **C)** Network-based connectivity analysis evaluating topological relation between Cds1-regulated phosphoproteins and relevant signalling pathways for *M. oryzae* appressorium-mediated plant infection. A protein-protein interaction network was generated using the STRING database using all available interaction sources including experimental evidence, curated databases, text-mining, and co-expression, and filtered by a score threshold of 0.7. Boxplots illustrate the background edge-count null distributions generated from 1000 degree-preserving network randomizations. Overlaid coloured dots represent the empirical edge counts prior to network randomization. For each pathway, an empirical *p* value was computed from the null edge-count distribution and adjusted using the Benjamini-Hochberg FDR. Red points highlight pathways with statistically significant connectivity (*p*_adj_<0.05); blue points indicate non-significant connectivity. **D)** Graphical representation of the network resulting from the connectivity analysis in C), including only the signalling pathways that are significantly (*p*_adj_<0.05) connected with potential direct and indirect Cds1 regulated phosphopeptides. Nodes represent individual proteins coloured according to their annotated signalling pathway, with red node borders highlighting candidate direct and indirect target phosphoproteins regulated by Cds1.

To identify peptides selectively regulated by Cds1, we filtered the 98 peptides for those showing reduced abundance in Δ*cds1* mutant upon HU treatment. This revealed 35 phosphosites, associated with 32 proteins that could potentially operate downstream of Cds1 in response to replication stress (Fig. 4A; Extended Data Fig.6). These included cell cycle associated proteins, such as the Never in Mitosis A-related kinase (NEK) NimA (MGG_03026), involved in control of G2/M progression^4^; Dbf2 kinase (MGG_02757) involved in septation^24^; a centromere kinetochore Zw10 (PF06248)-domain containing protein associated with the mitotic checkpoint in mammalian cells^25^; and the catalytic subunit of DNA polymerase δ (Pol δ) (MGG_08071), the major eukaryotic replicative polymerase primarily responsible for lagging-strand DNA synthesis and also involved in DNA repair^26^. We also found two septal pore-associated proteins Spa11 (MGG_16445) and Spa14 (MGG_03714), involved in septal pore organisation in response to hyphal damage^27,28^. Regarding polarity, cytoskeleton and morphogenesis components, we found the class V myosin Myo5 (MGG_16213), an actin-dependent molecular motor involved in intracellular cargo transport^16^; and Atg17 (MGG_07667) necessary for initiation of autophagy^7^. Moreover, we found transcription regulatory proteins, such as calcineurin-responsive TF Crz1 (MGG_05133)^29^, pH-responsive TF PacC (MGG_10150)^30^, bZIP TF Ap1 (MGG_12814)^31^, and Snt1 (MGG_14558) a Set3-like histone deacetylase protein that contributes to developmental regulation and pathogenic growth^32^. Together, these findings provide evidence that the phosphorylation of a diverse group of proteins is dependent on Cds1. While some of these proteins may act within the polarity control branch, directly linking Cds1 signalling to polarity regulation, others may operate in distinct but interconnected pathways that contribute to coordinating the cellular response to replication stress. Identifying which of these proteins are directly involved in controlling the polarity switch, and understanding how Cds1 regulates their activity, will be essential to elucidating the molecular mechanisms underlying this developmental response.

### Control of the Cds1 polarity module upon replication stress happens though phosphorylation of the NEK kinase NimA

Among Cds1-dependent phosphoproteins, we identified the NEK kinase NimA. NEKs have predominant roles in cell-cycle arrest in response to replication stress^33,34^. In *M. oryzae* NimA temperature-sensitive mutants (*nimA^ts^)* arrest at G2/M and develop non-melanised appressoria at semi-restrictive temperatures^4^. This is similar to the phenotype observed in *Δcds1* mutants treated with HU, suggesting that NimA could also be required for inhibition of isotropic growth during replication stress (Extended Data Fig.7). To test this idea, we generated NimA alleles with serine-alanine (*NimA^T478A,S519A,S574A^*; phosphodead allele) and serine-aspartate substitutions (*NimA^T478D,S519D,S574D^*; phosphomimetic allele) to prevent and mimic phosphorylation, respectively. These constructs were transformed into Guy11 and Δ*cds1* strains. Conidia of the NimA phosphomimetic and phosphodead mutants were inoculated onto hydrophobic glass slides ± HU to evaluate their ability to undergo either appressorium development or hyperpolarised growth at 24h. We found that in the absence of HU the phosphomimetic mutant Guy11:*NimA^T478D,S519D,S574D^* developed hyperpolarised elongated germlings unable to form appressoria, whereas the phosphodead mutant Guy11:*NimA^T478A,S519A,S574A^* developed melanised appressoria (Fig. 5A-C). These results are consistent with NimA dephosphorylation being required for the transition from polarised growth to appressorium development. Under replication stress, the phosphomimetic mutant Guy11:*NimA^T478D,S519D,S574D^* maintained hyperpolarised, elongated germlings, whereas the phosphodead mutant Guy11: *NimA^T478A,S519A,S574A^* initiated isotropic growth, resembling *nimA^ts^* phenotype (Extended Data Fig.7). In contrast, both Δ*cds1*:*NimA^T478D,S519D,S574D^* and Δ*cds1*:*NimA^T478A,S519A,S574A^* developed non-melanised appressoria, resembling the Δ*cds1* mutant, with a more pronounced phenotype in the phosphodead background. These results indicate that NimA phosphorylation contributes to maintenance of polarised growth under replication stress, but that this effect depends on the presence of Cds1. Consistent with these observations, analysis of developmental progression revealed that both NimA phosphodead and phosphomimetic mutants altered the distribution of developmental structures in the Guy11 background under HU treatment. However, their effects differed in Δ*cds1*, where the phosphomimetic variant partially favoured germling maintenance, while the phosphodead variant showed a distinct developmental profile. Together, these findings support a model in which Cds1 sustains NimA phosphorylation during replication stress, thereby maintaining polarised growth and preventing premature isotropic growth and inappropriate appressorium development when DNA replication is compromised (Fig. 5D). Thus, Cds1-dependent regulation of NimA provides a potential link between replication surveillance and polarity control during appressorium development.

**Figure 5.**
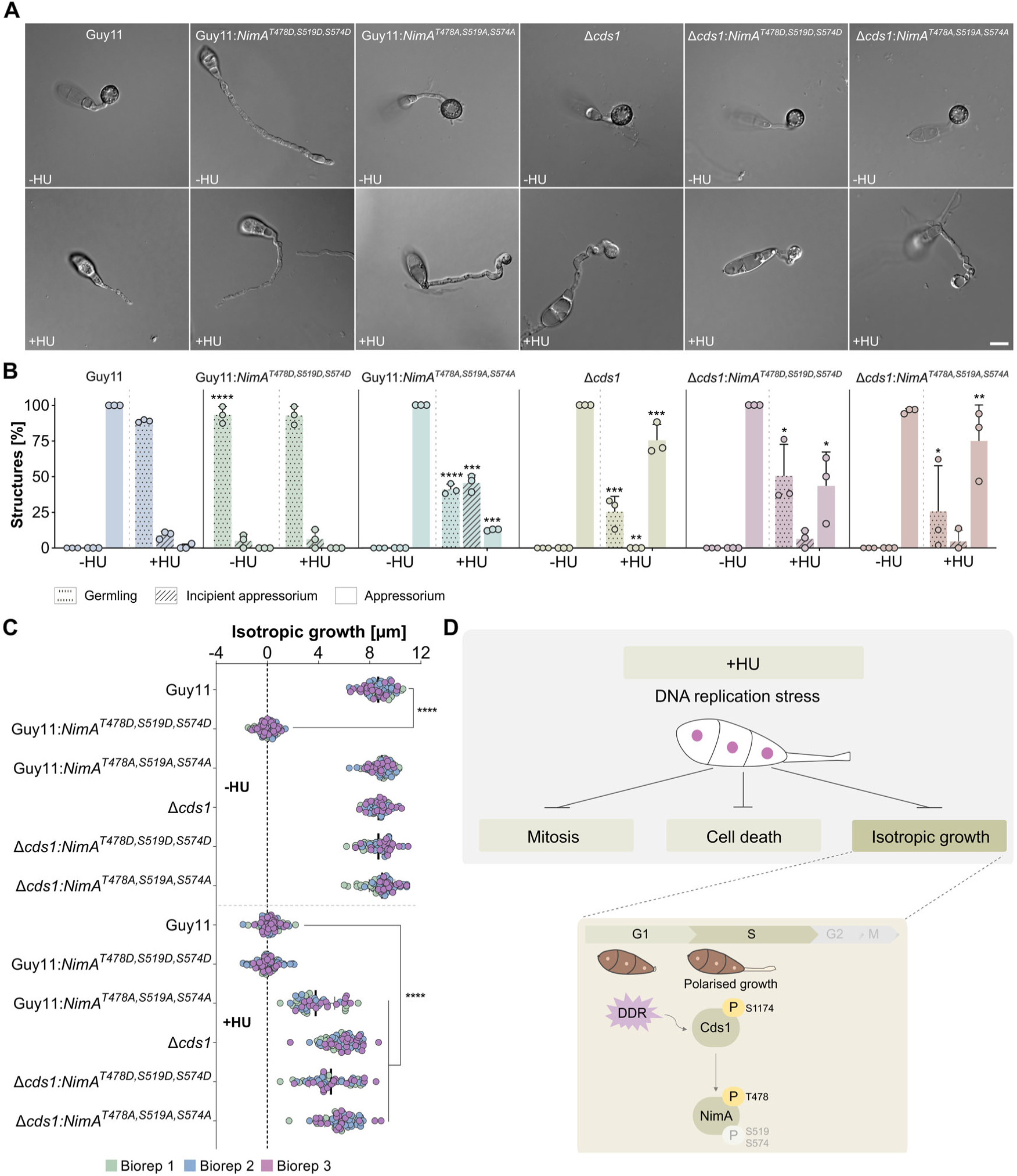
Cds1 acts specifically in the polarity module during DNA replication stress through action of the NEK kinase NimA. **A)** Micrographs to show appressorium development of Guy11, Δ*cds1*, and both strains Guy11 and Δ*cds1* null mutant expressing a phosphomimetic allele of NimA (Guy11:*NimA^T478D,S519D,S574D^* and Δ*cds1:NimA^T478D,S519D,S574D^*) and a phosphodead allele of NimA (Guy11*:NimA^T478A,S519A,S574A^* and Δ*cds1:NimA^T478A,S519A,S574A^*) at 24h in the presence or absence of 200mM HU (added at 1h). Scale bar, 10μm. **B)** Bar chart to show frequency of structures (germling, incipient appressorium or appressorium) of Guy11, Δ*cds1*, phosphomimetic alleles of NimA (Guy11:*NimA^T478D,S519D,S574D^* and Δ*cds1:NimA^T478D,S519D,S574D^*) and phosphodead alleles of NimA (Guy11*:NimA^T478A,S519A,S574A^* and Δ*cds1:NimA^T478A,S519A,S574A^*) in the presence or absence of HU. Values represent the mean ± SD (n=3 bioreplicates; total structures=1261; Unpaired Student’s t test; \**p<*0.05; \*\**p<*0.01; \*\*\**p<*0.001; \*\*\*\**p<*0.0001). **C)** Model to illustrate the signalling mediated by Cds1 in the presence of DNA replication stress. The inhibition of DNA replication activates Cds1 to sustain NimA phosphorylation which serves as the direct effector of the morphogenetic brake actin in polarity, halting isotropic expansion and allowing the development of a hyperpolarised germling.

## Discussion

For functional appressorium development, three major cellular processes are required: a switch from polar to isotropic growth of the germling, mitotic division in the apical conidial cell and regulated cell death of the conidium via autophagy and ferroptosis^4,7,8^. DNA replication acts as a key cellular switch controlling the execution of these developmental processes, such that perturbation of DNA replication prevents appressorium development leading to formation of a hyperpolarised germling^4,9^. In this study, we have provided evidence that replication stress extensively rewires the *M. oryzae* phosphoproteome, affecting 1,347 proteins. Our global clustering analysis has revealed that a substantial reconfiguration of phosphoproteome dynamics occurs in response to replication stress in the absence of Cds1, highlighting Cds1 as a key regulator of the phosphorylation dynamics underlying the cellular response to replication stress. Whereas in Guy11, phosphorylation profiles were associated with the dynamic regulation processes closely linked to infection-associated development, such as membrane trafficking, cytoskeletal organisation and autophagy, the *Δcds1* mutant displayed a shift towards phosphorylation profiles associated with transcriptional regulation under replication stress. Further comparative cluster analysis meanwhile revealed a redistribution of phosphopeptide populations between genotypes, some retaining largely conserved temporal dynamics, while others showed increased scaled abundance in the mutant. These differences highlight candidate proteins associated with appressorium development and morphogenesis, including Yak1 and Rcc1, as well as proteins potentially linking Cds1 signalling to polarity and cytoskeletal organisation, such as the Cro1/myosin-associated protein and the Rho GAP Rga1.

According to our findings, Cds1 acts as a regulatory link between genome integrity and developmental progression, linking phosphoproteome changes to an adaptive transcriptional response towards replication stress, probably by operating at the transcriptional level. We found, for example, key chromatin-remodelling regulators, such as the SWI/SNF complex, and TFs differentially phosphorylated in response to replication stress when Cds1 is lost. This is consistent with how the DDR operates in mammalian systems where chromatin remodelling acts as the primary response to open chromatin so that repair can take place^35^. Homologues of Cds1 in other species, such as Rad53 of *S. cerevisiae*, have been shown, for instance, to regulate gene expression through direct interaction with TFs and promoter regions during replication stress^36–39^. Determining which TFs interact with Cds1 and defining their DNA-binding sites during replication stress will be important to establish how Cds1 couples checkpoint signalling to transcriptional regulation. Our data show that Cds1-dependent phosphorylation signalling includes Ap1^31^, PacC^30^ and Crz1^29^ as their phosphorylation was altered in *Δcds1.* PacC^30^ and Crz1^29^ could integrate environmental and cellular signals to regulate transcriptional programmes associated with general stress adaptation and membrane homeostasis. But Ap1 might provide a mechanism by which replication checkpoint signalling is coupled to the transcriptional response required to mitigate oxidative and metabolic consequences of prolonged S-phase arrest. In yeast and other fungi, Ap1-TFs are central regulators of oxidative and genotoxic stress responses, conditions that arise during replication stress through increased intracellular reactive oxygen species (ROS)^40^. In *S. cerevisiae*, the Ap1 homologue, Yap1 drives transcription of enzyme-encoding genes that scavenge ROS, maintaining the intracellular pool of NADPH oxidases^41^. This suggests that Ap1 could drive NADPH oxidase activity in *M. oryzae*, which is essential for correct appressorium development and cytoskeletal dynamics^42,43^, and thus, to control polarity under replication stress.

One of the main findings of our study is that Cds1 acts specifically in polarity *via* the NEK kinase NimA during replication stress. In our model, replication stress activates Cds1 preventing NimA dephosphorylation to promote hyperpolarised growth. NimA constitutes a node where the S-phase checkpoint controls the decision to sustain polarised growth or initiate appressorium development, ensuring that morphogenesis is subordinated to DNA integrity. The connection of NEKs with polarity control is an emerging area of investigation. In the model plant *Arabidopsis thaliana,* for example, NEK6 phosphorylates β-tubulin to promote selective microtubule depolymerisation to regulate directional cell elongation^44,45^. In *M. oryzae*, perturbation of microtubules with benomyl arrests cells at G2/M and results in formation of non-melanised appressoria, a phenotype resembling that of the *nimA^ts^* mutant^4^. Although this does not establish a direct role for NimA in microtubule regulation, the phenotypic similarity raises the possibility that NimA may coordinate developmental polarity through microtubule dynamics. The differential effects of NimA phosphosite substitutions in the Guy11 and *Δcds1* backgrounds suggest that NimA-mediated regulation of developmental progression is influenced by the broader Cds1-dependent signalling network. If NimA were the sole downstream effector through which Cds1 controls the developmental response to replication stress, mimicking its phosphorylation state might be expected to bypass the requirement for Cds1 and restore the wild-type response. However, the inability of the phosphomimetic NimA variant to fully recapitulate the Guy11 phenotype in *Δcds1* mutants argues against such a simple linear signalling relationship. Instead, Cds1 likely regulates additional effectors or cellular processes that contribute to the coordinated control of polarity and developmental progression, either acting in parallel with NimA or providing regulatory inputs required for its full functional output. Thus, although NimA phosphoregulation contributes to the developmental response to replication stress, its effects cannot be understood independently of the broader Cds1 signalling context. These findings support a model in which Cds1 coordinates multiple regulatory inputs, with NimA representing one component of a wider network that integrates genome surveillance with infection-associated development.

What then are the regulators that mediate mitotic and conidial cell death arrest following DNA replication stress? Identifying these regulatory factors that engage with additional modules operating either in parallel with Cds1, or upstream is important to determine how replication stress is sensed and coupled to mitotic arrest and ferroptosis-mediated cell death. A plausible scenario could be through the *ataxia telangiectasia* mutated (ATM)/ATM- and Rad3-related (ATR) checkpoint kinases. In mammalian cells ATM/ATR coordinates cell cycle arrest and ferroptosis in response to replication stress^46–48^. ATM can phosphorylate the p53 tumor suppressor at S15, promoting long-term cell cycle arrest inducing p21 transcription to inhibit cyclin-dependent kinase (CDK) complexes^46,47^. Although *M. oryzae* does not have a direct p53-p21 equivalent, a similar mechanism could involve Mec1/Tel1-dependent regulation of Ndt80-like TFs that represent potential candidates in fungal species to control CDK activity through cell-cycle inhibitory proteins.

The identification of ATM/ATR as regulators of ferroptosis through non-canonical mechanisms provides a potential conceptual framework for investigating this Cds1-independent branch^48^. DDR-associated regulation of iron homeostasis, redox balance and lipid metabolism could for instance, potentially represent mechanisms through which replication stress prevents cellular changes required for ferroptotic conidial cell death^48^. P53 has also been implicated in ferroptosis regulation by limiting Nox1-dependent lipid peroxidation^49^. In *M. oryzae*, Nox1 is an established regulator of NADPH oxidase-derived ROS and lipid peroxidation, implicated in ferroptosis-mediated conidial cell death^8,42^. This raises the possibility that the DDR intersects with Nox1-dependent ROS network independently of Cds1 to influence the cellular conditions underlying ferroptotic conidial cell death in response to replication stress. DDR signalling and ferroptotic pathways therefore represent partially interconnected but separable stress-response programmes, with Cds1 regulating polarity, while other pathways independently controlling conidial cell death and cell-cycle progression. Our findings reveal a previously unrecognised layer of coordination between DNA replication, checkpoint signalling and infection-associated development, suggesting that S-phase progression is coupled not only to developmental commitment but also to the asymmetric developmental trajectories and distinct cell fates of individual conidial cells.

## Materials and methods

### Fungal strains, growth conditions and plant infection assays

All the fungal isolates used in and generated by this study are stored in the laboratory of M.O-R. (Public University of Navarre). *Magnaporthe oryzae* strains were incubated for 10d at 24°C under a 12/12h day/night photoperiod on solid complete medium (CM)^50^. For complementation assays, solid CM was supplemented with stress-inducing agents, including 0.01% methyl methanesulfonate (MMS), 100µg/ml congo red, 2.5mM caffeine, 5mM H_2_O_2_, 0.8M NaCl, 1M sorbitol and 0.1% sodium dodecyl sulphate (SDS). Fungal transformations were carried out as previously described^7^. Susceptible barley (*Hordeum vulgare*) cultivar Golden Promise was used for plant infection assays. Plants were grown under controlled environmental conditions with a day/night temperature of 26/24°C day/night temperature, 16/8h light/dark photoperiod and 85% relative humidity. One-week-old barley leaves were spot-inoculated with 20μL of conidial suspension (1×10^5^ conidia mL^−1^ in 0.2% gelatine) and incubated 2°C in humidity chambers for 5d. Lesions were excised and transferred to humidity chambers and incubated for 2d. Each lesion was transferred to 2mL tube with 300μL of double-distilled sterile water, and spores were recovered by vortex mixing and quantified. Experiments were repeated at least three independent times.

### Generation of fungal strains

Polymerase chain reaction products were amplified from *M. oryzae* DNA or plasmid templates using primers listed in Supplementary Table 7. Point mutations to construct Cds1 phosphoalleles were generated using site-directed mutagenesis and In-Fusion cloning (Clontech Laboratories). Cds1 fragments were cloned into pCB1532 containing a sulfonylurea-resistant allele of the ILV2 gene encoding acetolactate synthase under the *A. nidulans* TrpC promoter. Plasmid constructs were introduced into Δ*cds1* null mutant^9^ and transformants were selected on chlorimuron ethyl (100 μg mL^−1^). Presence of the phosphomimetic and phosphodead alleles was confirmed by PCR and verified by Sanger sequencing.

Targeted gene replacement of NimA phosphoalleles (*NimA^T478D,S519D,S574D^* and *NimA^T478A,S519A,S574A^*) in *M. oryzae* were generated using the split marker technique^51^. Gene-specific split marker constructs for NimA phosphoalleles were amplified using the primers listed in Supplementary Table S7, from *M. oryzae* DNA or plasmid templates, fused with the sulfonylurea-resistance cassette (*ILV2*) and transformed either into Guy11 or Δ*cds1* null mutant. Transformants were selected on chlorimuron ethyl (100 μg mL^−1^) and confirmed by whole genome sequencing.

Plasmids expressing H1-GFP, H1-tdTomato and Sep4-GFP fusion proteins^9^ were introduced into Guy11 and Δ*cds1* null mutant^9^ strains. Guy11:*NimA^E37G^* H1-GFP strain^4,52^ was also used in this study.

### Whole genome sequencing

Total DNA was isolated using NucleoSpin Plant II kit (Macherey-Nagel) following manufacturer’s instructions. Whole genome sequencing was performed on a NovaSeq X Plus (PE150), with two lanes per sample (Novogene). BAM files were generated from the raw reads using BWA-MEM2 (IGV viewer) and aligned against 70-15 *M. oryzae* reference genome. Data were analysed using Galaxy platform^53^.

### *In vitro* appressorium development assay and live-cell imaging

For microscopic observations 50μL of a conidial suspension (5×10^4^ spores mL^−1^) was inoculated onto a borosilicate 18mm×18mm glass coverslips (Menzel-Gläser) and incubated in a controlled-environment chamber at either 23-24°C or 29°C (at semi-restrictive temperature). When required, hydroxyurea (HU) (Sigma) was added to a final concentration of 200mM at 1h post inoculation. Development of appressoria was monitored by using a DMi8 inverted microscope (Leica), and images were captured by using a LED5 camera (Lumencor) with THUNDER Imaging Systems technology (Leica). Structures were counted at 24h to determine the frequency of appressorium formation. High throughput appressorial assays were carried out as previously described^21^.

### Protein extraction and phosphopeptide enrichment

Lyophilized samples from two independent biological replicates were resuspended in extraction buffer (8M urea, 150mM NaCl, 100mM Tris pH 8, 5mM EDTA, 1 μg mL^−1^ aprotinin and 2 μg mL^−1^ leupeptin) and mechanically disrupted homogenates were centrifuged at 16,000×g for 10min at 4°C using a 5415D microcentrifuge (Eppendorf). The supernatant was collected to determine the total protein concentration (Bradford assay). For phosphopeptide enrichment 1.5mg of total protein extract was dissolved in an ammonium bicarbonate buffer solution containing 8M urea. Protein extracts were first reduced with 5mM Tris(2-carboxyethyl)phosphine for 30min at 30°C with gentle shaking. This was followed by the alkylation of cysteine residues with 40mM iodoacetamide for 1h at room temperature. Samples were diluted to a final concentration of 1.6M urea in 50mM ammonium bicarbonate, after which they were digested overnight with trypsin (Promega; enzyme-to-substrate ratio of 1:100). C18 SepPak columns (Waters) were used to purify peptide digests^54^ and phosphopeptides were enriched using titanium dioxide (GL Sciences) with phthalic acid as a modifier^55^. Phosphopeptides were eluted by a pH shift to pH 10.5 and immediately purified using C18 microspin columns (The Nest Group Inc., 5-60μg loading capacity). Samples were desiccated in a SpeedVac, stored at −80°C, and then re-suspended in a solution of 2% acetonitrile and 0.1% trifluoroacetic acid prior to mass spectrometry analysis.

### Mass-spectrometry analysis

LC-MS/MS analysis was performed as described before^56^ using an Orbitrap Eclipse Tribrid equipped with a FAIMS (Field Asymmetric Ion Mobility Spectrometry) interface with the following modifications. Approximately 10% of the enriched phosphopeptide sample was loaded onto a trap cartridge (PepMap™ Neo TrapCartridge, C18, 5μm, 0.3×5mm, Thermo) with 0.1% TFA at 15μl min^-1^ for 3 min. The trap column was then switched in-line with the analytical column (Aurora Frontier TS, 60cm nanoflow UHPLC column, ID 75μm, reversed phase C18, 1.7μm, 120Å; IonOpticks, Fitzroy, Australia) for separation at 60°C using the following gradient of solvents A (water, 0.1% formic acid) and B (80% acetonitrile, 0.1% formic acid) at a flow rate of 0.26 μl min^-1^: 0-3min 3% B (parallel to trapping); 3-10min increase B (curve 4) to 7%; 10-148min linear increase B to 50; followed by a ramp to 99% B for 10min and re-equilibration to 0% B, for a total of 180min runtime. Mass spectrometry data were acquired with the FAIMS device set to three compensation voltages (−35V, −50V, −65V) at standard resolution for 1.0s each with the following MS settings in positive ion mode: Orbitrap resolution 120K, profile mode, mass range m/z 300-1800, normalized AGC target 100%, max inject time 50ms; MS2 in Ion Trap Turbo scan mode; quadrupole isolation window 1Da, charge states 2-5, threshold 1e4, HCD CE=30, AGC target standard, max. injection time dynamic, dynamic exclusion 1 count for 15s with mass tolerance of ±10ppm, one charge state per precursor only.

### Data analysis and label free quantification at MS1 level

Raw data files were processed using Proteome Discoverer 2.5 (Thermo Fisher Scientific) and peptide quantification was performed as described recently^11^. Raw data were searched against an in-house constructs and contaminants database and *M. oryzae* (isolate 70-15, version 8) database. The processing workflow was made up of the Sequest HT search engine, Percolator (for target/decoy selection) and IMP-ptmRS (to calculate modification site probabilities). Tryptic peptides with up to 2 possible mis-cleavage and charge states +2, +3, +4 and +5 were allowed in the search. The following modifications were included: oxidised methionine (variable); phosphorylation on serine (S), threonine (T) and tyrosine (Y) (variable); and carbamidomethylated cysteine (fixed). The maximum number of the same variable modification per peptide was limited to 3 and total number of variable modifications to four per peptide. Data search was performed with monoisotopic precursor and fragment ion mass tolerance set to 10ppm and 0.6Da, respectively.

### Differential phosphosite statistical analysis

All calculations were performed using R (v4.5.0).), the resulting scripts are provided in the following GitHub repository https://github.com/ibarrioh/MagnaPhospho_deltaCDS1. Modified peptides were filtered from the file generated by Proteome Discoverer 2.5 (Thermo Fisher Scientific) to select phosphorylated peptides and in case of redundancy (several peptides covering the same phosphorylation site due to missed cleavage or other modifications), the most intense ones were kept. Normalization was not needed as it was already computed in Proteome discoverer 2.5 (Thermo Fisher Scientific). Phosphorylated peptides that were identified in both biological replicates in at least one condition were selected to look for significant differences between Guy11 and Δ*cds1* null mutant (independently). Missing values were imputed using a random distribution with a median shift of 1.8 and a standard deviation of 0.3, adapted from Perseus software^57^. Differential phosphorylation abundance analysis for each treatment (in the presence or absence of HU at 1.5, 2 and 4h) versus baseline at 1h, was computed using the Limma package from Bioconductor (v3.64.1)^58^. For each comparison the standard protocol was followed, a linear model was fitted to the phosphorylation abundance data using lmFit function, and statistical significance was assessed using empirical Bayes moderation with eBayes function. Log_2_ fold-changes (log_2_FC), *p*-values (*p*), and Benjamini-Hochberg false discovery rate (FDR)-adjusted p-values (*p*_adj_) were extracted using topTable function. Changes in phosphorylation abundance were considered significant if log_2_FC<-1; log_2_FC>1; *p*_adj_*<*0.05.

### Clustering and Gene Ontology (GO) enrichment analysis

Differential phosphopeptides (log_2_FC<-1; log_2_FC>1; *p*_adj_*<*0.05) were selected, scaled and clustered using hierarchical clustering (Euclidean distance, ward2 method, k=8) with base R. The resulting matrix was represented as a heatmap using pheatmap package (v1.0.12). The Gene Ontology annotation for *Magnaporthe oryzae* MG8 from ENSEMBL was mined using Biomart and an enrichment analysis was performed using the Bioconductor package clusterProfiler (v4.16.0) for Molecular Function (MF), Biological Process (BP), and Cellular Component (CC). Terms with a *p*_adj_<0.05 were considered as significantly overrepresented and plotted. Multivariate differences across peptide profiles were evaluated using a three-way PERMANOVA^12^.

### Identification and prediction of Cds1 regulated phosphorylation sites and network analysis

Differential phosphopeptides (*p*_adj_*<*0.01) whose phosphorylation abundance either decreased (log_2_FC<-1) in Δ*cds1* null mutant and it is not regulated in Guy11 or increased (log_2_FC>1) in Guy11 and is not regulated in Δ*cds1* null mutant at the same condition, were isolated as the population of peptides whose phosphorylation abundance was regulated by Cds1 activity.

The probability sequence LOGO of amino acid frequencies centred around phosphorylated residues was calculated using the R package ggseqlogo (v0.2). For peptides having more than one site, the ones with arginine at −5, −3 and −2 positions from the phosphorylated residue were selected. Next, two different computational approaches were used to predict Cds1 kinase activity in all phosphorylated serine and threonine mapped by the peptides. First, the kinase library (https://kinase-library.phosphosite.org/kinase-library/) was used to identify sites assigned with a percentile bigger than 90 to either CHK1 or CHK2 (human homologues of Cds1) and were selected as possible Cds1 targets. Second, NetPhosPan (https://services.healthtech.dtu.dk/services/NetPhospan-1.0/) was used to score the sites likelihood to be phosphorylated by Cds1 protein kinase domain (Pfam domain PF00069) and sites with a prediction score bigger than 0.5 were selected.

A network-based method using R package igraph (v2.1.4) was used to assess the connectivity between phosphorylated sites regulated by Cds1 activity and a list of manually curated pathways relevant to *M. oryzae* biology provided by the Osés-Ruiz group. First, protein-protein interactions were represented as an undirected graph using the STRING database (v12.0.0). After removal of self-loops and redundant edges, the number of edges connecting candidate phosphorylated proteins (Group A) to proteins belonging to each pathway (Group B) was quantified. To determine whether the observed connectivity exceeded that expected by chance, degree-preserving network randomization was performed using 1000 rewired networks. For each pathway, an empirical *p*-value was computed from the null distribution of edge counts, and *p*-values were adjusted using the Benjamini-Hochberg false discovery rate (FDR). Connections with a *p*_adj_<0.05 were considered as significant.

### Use of AI tools

AI-assisted tool (OpenAI) was used to improve clarity in the language of the manuscript.

### Statistical analysis

Appressorial and infection assays were conducted with at least three independent biological replicates. Data were analysed using an Unpaired Student’s t test, with *p*<0.05 being considered significant: *p*<0.05(*), *p*<0.01(**), *p*<0.001(***) and *p*<0.0001(****). Bar graphs and dot plots show the mean ± standard deviation (SD) and were generated using Prism 8 (GraphPad).

## Data availability

The proteomic data described in this study have been deposited into the ProteomeXchange Consortium via PRIDE^59^ partner repository with the dataset identifier XXX. The *M. oryzae* genome database used in this study was MG8 from ENSEMB. All *M. oryzae* strains generated in this study are freely available on request from the corresponding author. Source data are provided with this paper.

## Code availability

Original source code for the data analysis in this paper can be found in Github at https://github.com/ibarrioh/MagnaPhospho_deltaCDS1 and Zenodo at 10.5281/zenodo.23840939.

## Acknowledgements

This project was supported by grants awarded to: M.O.R. is a recipient of the Ramon y Cajal grant (RYC2021-032146-I) funded by MCIN/AEI/10.13039/5011000110033, Spanish Ministry of Science and Innovation Grant (PID2020120188RJ-I00 and PID2024-160870NB-I00), financed by MICIN/AEI, and the European Research Council Starting Grant CELL-ENEITY (HORIZON-ERC2021-101076478). N.J.T.: European Research Council Advanced Grant SEPBLAST awarded under the UKRI guarantee scheme (EP/X022439/1), the Gatsby Charitable Foundation, and The Biotechnology and Biological Sciences Research Council Institute Strategic Project in Advancing Plant Health (BB/Y002997/1).

## Author Contributions

M.O-R. conceptualized the project. Experimental analyses were carried out by M.U., N.C-M., A.F., X.G., S.G.M.J. and M.O-R. I.B. and F.L.H.M carried out phosphoproteomic analysis. I.B. and S.G.M.J carried out bioinformatic analysis. The paper was written by M.U. and M.O-R., with contributions from all authors.

