## Extended Data for "The FHA-domain kinase Cds1 couples replication stress to infection-related development in the blast fungus *Magnaporthe oryzae*": Urra et al.,_Extended Data_10 Dec 2026.pdf

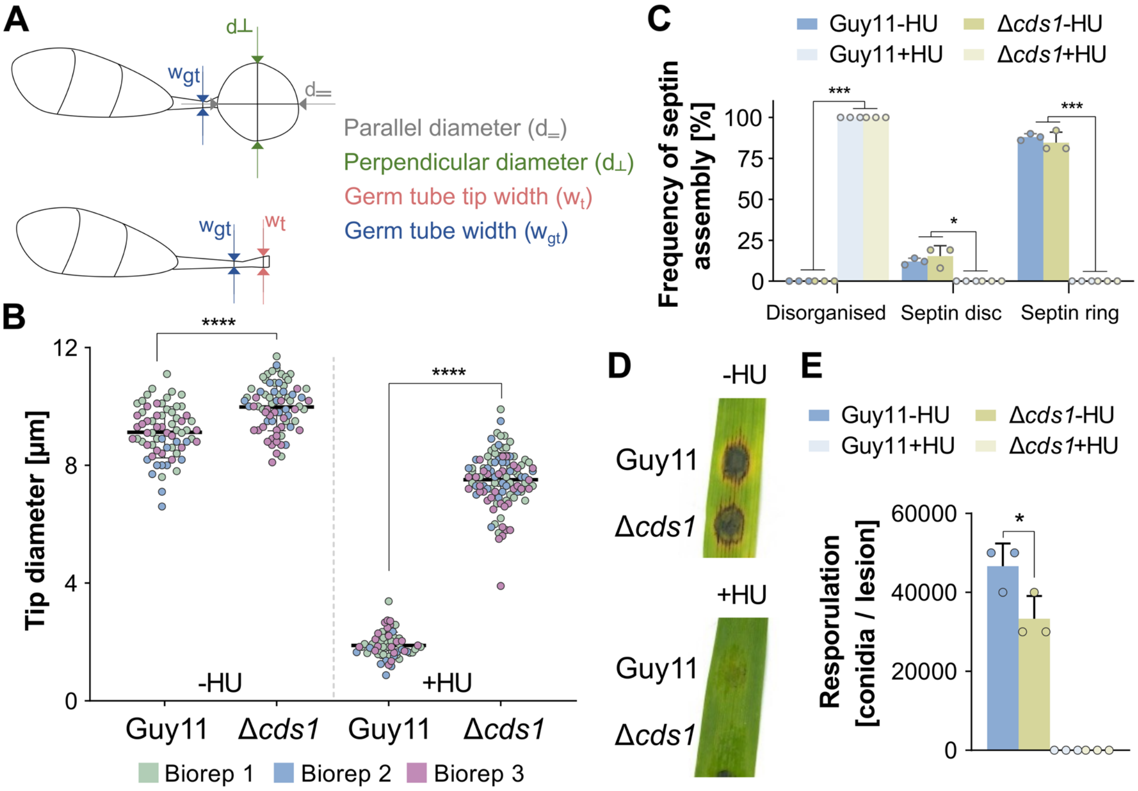


**Extended Data Fig. 1. DNA replication stress impairs septin ring assembly at the appressorium pore and restricts isotropic tip expansion of the germ tube. A)** Schematic representation of a germinating conidium showing the parameters used for morphometric calculations. Parallel ($d_{=}$) and perpendicular ($d_{\perp}$) diameters were measured relative to the germ tube axis. Germ tube width ($w_{gt}$) and germ tube tip width ($w_t$) were measured perpendicular to the germ tube axis. The tip diameter for mature appressoria was calculated as the arithmetic mean of two orthogonal diameters ($d_{=}+d_{\perp}/2$). For undifferentiated germlings, the tip diameter corresponds to $w_t$. The isotropic growth degree (IGD) was calculated as the difference between the tip diameter and the germ tube tip width. For appressoria, the isotropic growth was calculated as $(d_{=}+d_{\perp}/2)-w_{gt}$; for germlings, the isotropic growth was calculated as $w_t-w_{gt}$. **B)** Dot plot to show tip diameter of developed appressoria in Guy11 and Δ*cds1* null mutant in the presence and absence of HU. Parallel and perpendicular diameters were measured relative to the germ tube axis. Germ tube width and germ tube tip width were measured perpendicular to the germ tube axis. The tip diameter for appressoria was calculated as the arithmetic mean of two orthogonal diameters. For undifferentiated germlings, the tip diameter corresponds to the germ tube tip width. Individual data points correspond to single appressorial structures, with horizontal lines and error bars indicating the ± SD (n=3 bioreplicates; total structures=298; Unpaired Student’s t test *versus* Guy11; $****p<0.0001$). **C)** Bar chart to show frequency of septin assembly (disorganised, presence of a septin disc or presence of a septin ring) in Guy11 and Δ*cds1* null mutant in the presence and absence of HU. Values represent the mean ± SD (n = 3 bioreplicates; total structures=584; Unpaired Student’s t test; $*p<0.05$; $***p<0.001$). **D)** Representative images of leaf drop infection assay on 1-week-old barley seedlings

(Golden Promise) inoculated with $10^5$ conidia $mL^{-1}$ in 0.2% gelatine of Guy11 and Δ*cds1* null mutant. Conidia were incubated in the presence or absence of 200mM HU, added at 1h. **E)** Bar chart to show quantification of fungal resporulation measured as total number of conidia recovered per lesion. Values represent the mean ± SD (n=3 bioreplicates; Unpaired Student’s t test; $*p<0.05$).

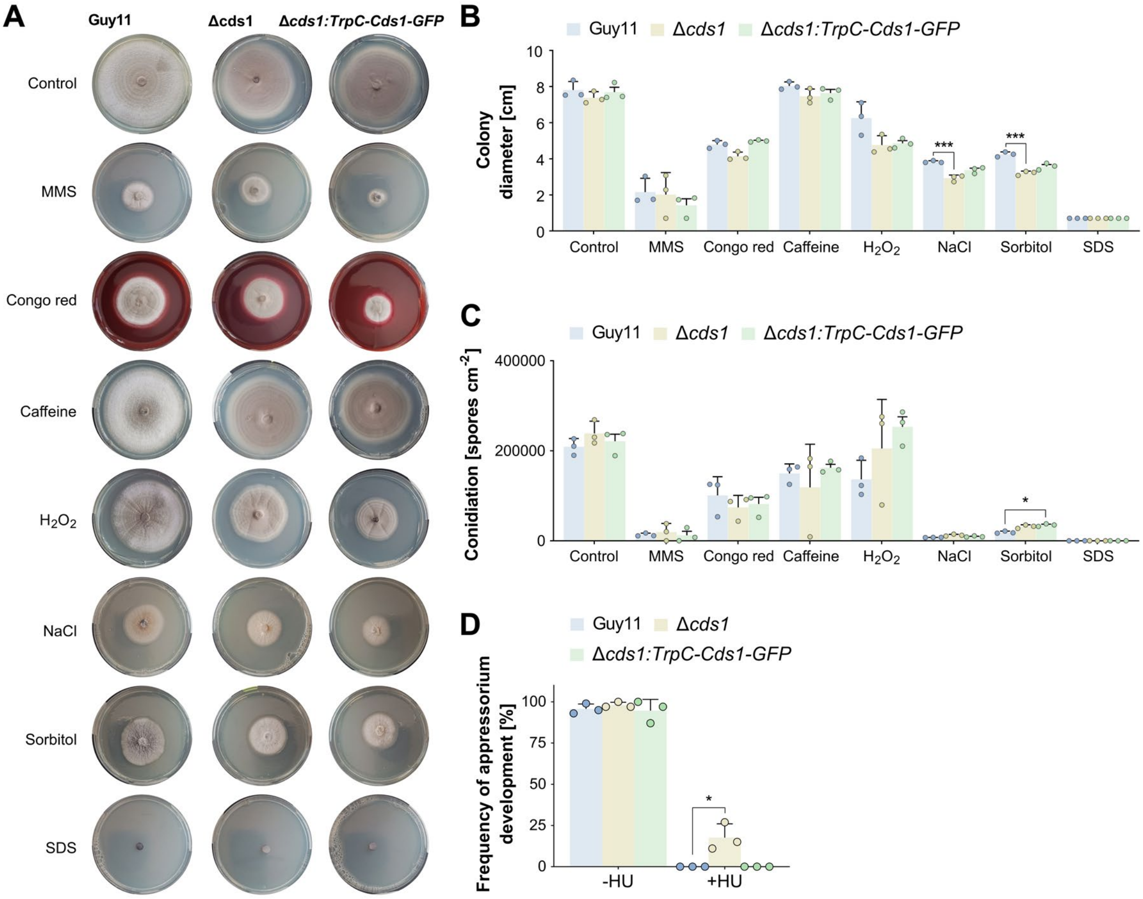


**Extended Data Fig. 2. Complementation of Δ*cds1* null mutant. A)** Representative images to show colony growth after 10d of Guy11, Δ*cds1* null mutant and Δ*cds1:TrpC-Cds1-GFP* complemented strain onto CM solid media supplemented with stress-inducing agents: 0.001% methyl methanesulfonate (MMS), 100µg/ml congo red, 2.5mM caffeine, 5mM $H_2O_2$, 0.8M NaCl, 1M sorbitol, and 0.1% sodium dodecyl sulphate (SDS). **B)** Bar chart to show colony growth of Guy11, Δ*cds1* null mutant and Δ*cds1:TrpC-Cds1-GFP* strains onto CM solid media supplemented with stress-inducing agents. Colony growth was calculated as the mean of two orthogonal colony diameter measurements after a growth period of 10d. Values represent the mean ± SD (n=3 bioreplicates; Unpaired Student’s t test *versus* Guy11; ***$p<0.001$). **C)** Bar chart to show conidiation (number of spores per $cm^2$ of the fungal colony) at 10d of Guy11, Δ*cds1* null mutant and Δ*cds1:TrpC-Cds1-GFP* strains grown in CM solid media supplemented with stress-inducing agents. Values represent the mean ± SD (n=3 independent biological replicates; Unpaired Student’s t test *versus* Guy11; *$p<0.05$). **D)** Bar chart to show frequency of appressorium formation in Guy11, Δ*cds1* null mutant and Δ*cds1:TrpC-Cds1-GFP* strains germinated onto hydrophobic cover slips in the presence or absence of 200mM HU, added at 1h and observed at 24h. Values represent the mean ± SD (n=3 bioreplicates; total structures=1705; Unpaired Student’s t test versus Guy11; *$p<0.05$).

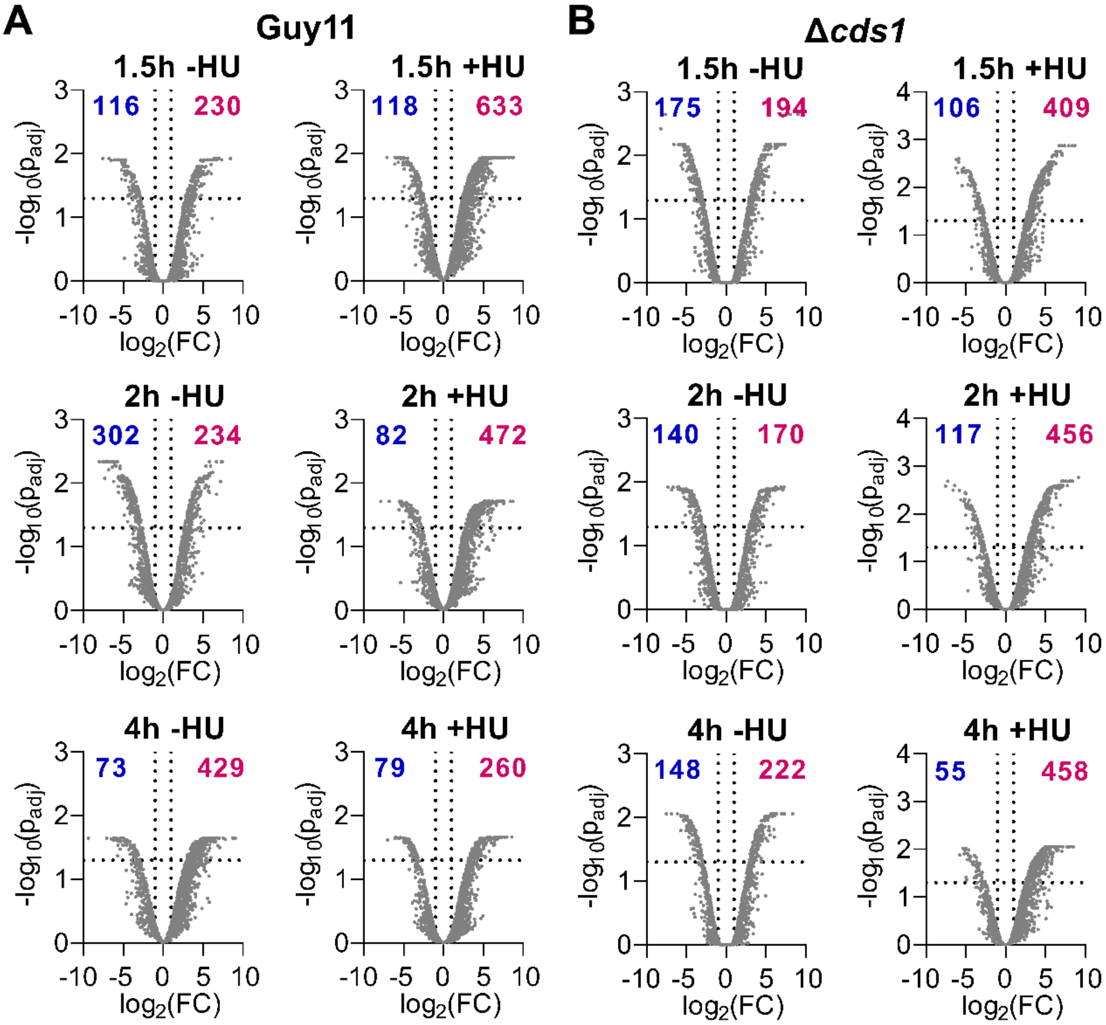


**Extended Data Fig. 3. Volcano plots to show number of differentially phosphorylated peptides** in **A)** Guy11 and **B)** Δ*cds1* null mutant. Points represent individual phosphopeptides showing $\log_2$ phosphorylation abundance values at 1.5, 2 and 4h relative to baseline (1h). Dashed lines represent significant thresholds. Differentially regulated phosphopeptides were determined using empirical Bayes moderated t tests (Limma) with Benjamini-Hochberg FDR; $p_{adj}<0.05$; $\log_2 FC<-1$; $\log_2 FC>1$; n=2 independent biological replicates.

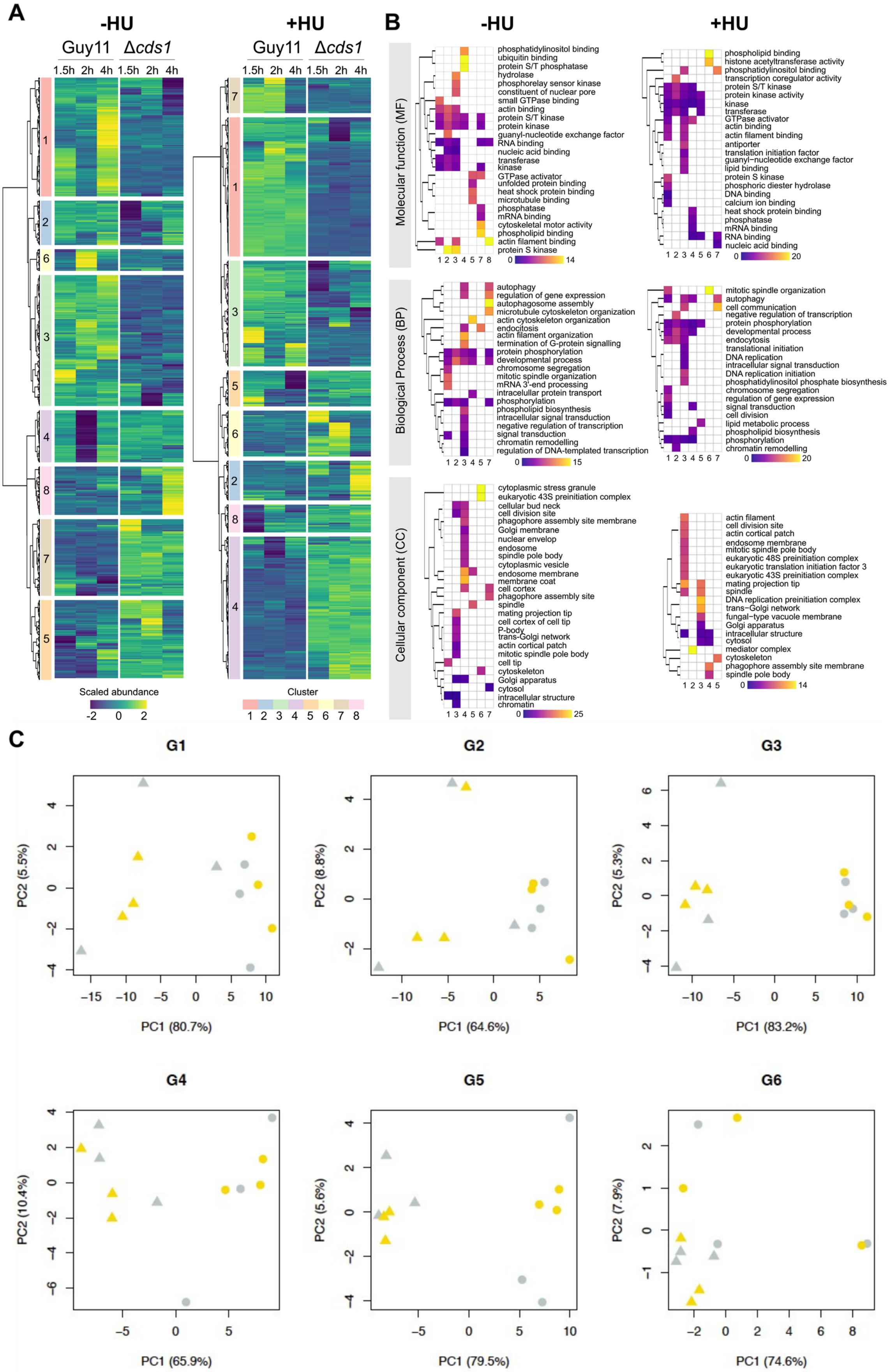

A
-HU
Guy11
Δcds1
1.5h 2h 4h 1.5h 2h 4h
1
2
6
3
4
8
7
5
Scaled abundance
-2 0 2
+HU
Guy11
Δcds1
1.5h 2h 4h 1.5h 2h 4h
7
1
3
5
6
2
8
4
Cluster
1 2 3 4 5 6 7 8
B
-HU
+HU
Molecular function (MF)
phosphatidylinositol binding
ubiquitin binding
protein S/T phosphatase
hydrolase
phosphorelay sensor kinase
constituent of nuclear pore
small GTPase binding
actin binding
protein S/T kinase
protein kinase
guanyl-nucleotide exchange factor
RNA binding
nucleic acid binding
transferase
kinase
GTPase activator
unfolded protein binding
heat shock protein binding
microtubule binding
phosphatase
mRNA binding
cytoskeletal motor activity
phospholipid binding
actin filament binding
protein S kinase
1 2 3 4 5 7 8
0 14
phospholipid binding
histone acetyltransferase activity
phosphatidylinositol binding
transcription coregulator activity
protein S/T kinase
protein kinase activity
kinase
transferase
GTPase activator
actin binding
actin filament binding
antiporter
translation initiation factor
guanyl−nucleotide exchange factor
lipid binding
protein S kinase
phosphoric diester hydrolase
DNA binding
calcium ion binding
heat shock protein binding
phosphatase
mRNA binding
RNA binding
nucleic acid binding
1 2 3 4 5 6 7
0 20
Biological Process (BP)
autophagy
regulation of gene expression
autophagosome assembly
microtubule cytoskeleton organization
actin cytoskeleton organization
endocitosis
actin filament organization
termination of G-protein signalling
protein phosphorylation
developmental process
chromosome segregation
mitotic spindle organization
mRNA 3'-end processing
intracelullar protein transport
phosphorylation
phospholipid biosynthesis
intracellular signal transduction
negative regulation of transcription
signal transduction
chromatin remodelling
regulation of DNA-templated transcription
1 2 3 4 5 7
0 15
mitotic spindle organization
autophagy
cell communication
negative regulation of transcription
protein phosphorylation
developmental process
endocytosis
translational initiation
DNA replication
intracellular signal transduction
DNA replication initiation
phosphatidylinositol phosphate biosynthesis
chromosome segregation
regulation of gene expression
signal transduction
cell division
lipid metabolic process
phospholipid biosynthesis
phosphorylation
chromatin remodelling
1 2 3 4 5 6 7
0 20
Cellular component (CC)
cytoplasmic stress granule
eukaryotic 43S preinitiation complex
cellular bud neck
cell division site
phagophore assembly site membrane
Golgi membrane
nuclear envelop
endosome
spindle pole body
cytoplasmic vesicle
endosome membrane
membrane coat
cell cortex
phagophore assembly site
spindle
mating projection tip
cell cortex of cell tip
P-body
trans-Golgi network
actin cortical patch
mitotic spindle pole body
cell tip
cytoskeleton
Golgi apparatus
cytosol
intracellular structure
chromatin
1 3 4 5 6 7
0 25
actin filament
cell division site
actin cortical patch
endosome membrane
mitotic spindle pole body
eukaryotic 48S preinitiation complex
eukaryotic translation initiation factor 3
eukaryotic 43S preinitiation complex
mating projection tip
spindle
DNA replication preinitiation complex
trans−Golgi network
fungal−type vacuole membrane
Golgi apparatus
intracellular structure
cytosol
mediator complex
cytoskeleton
phagophore assembly site membrane
spindle pole body
1 2 3 4 5
0 14
C
G1
PC2 (5.5%)
4 2 0 −2 −4
−15 −10 −5 0 5 10
PC1 (80.7%)
G2
PC2 (8.8%)
4 2 0 −2
−10 −5 0 5
PC1 (64.6%)
G3
PC2 (5.3%)
6 4 2 0 −2 −4
−10 −5 0 5 10
PC1 (83.2%)
G4
PC2 (10.4%)
4 2 0 −2 −4 −6
−5 0 5
PC1 (65.9%)
G5
PC2 (5.6%)
4 2 0 −2 −4
−5 0 5 10
PC1 (79.5%)
G6
PC2 (7.9%)
2 1 0 −1
−2 0 2 4 6 8
PC1 (74.6%)

**Extended Data Fig. 4. Genotype is the main determinant of variability between samples. A)** Heatmap to show the hierarchical clustering of differentially phosphorylated peptides during the time course in the presence and absence of 200mM HU added at 1h in Guy11 and Δ*cds1* null mutant. Rows represent individual phosphopeptides showing scaled abundance values at 1.5, 2 and 4h relative to baseline (1h). Rows were ordered by Euclidean hierarchical clustering and grouped into eight clusters (Clusters 1-8). Differentially regulated phosphopeptides were determined using empirical Bayes moderated t tests (Limma) with Benjamini-Hochberg FDR; $p_{adj}<0.05$; $\log_2FC<-1$; $\log_2FC>1$; n=2 independent biological replicates. **B)** Heatmap to show functional enrichment analysis of Gene Ontology (GO) terms across the eight phosphopeptide clusters (Clusters 1-8). Significantly enriched GO categories are grouped by Molecular Function (MF), Biological Process (BP) and Cellular Component (CC). Shading intensity from purple to yellow corresponds to the enrichment factor, only significant terms are coloured ($p_{adj}<0.05$). White indicates a non-significant enrichment of GO terms. **C)** Scatter plot to show the first two principal components (PC1 and PC2) for the top six phosphopeptide modules with a significant Jaccard index. The shapes indicate genotype, where circles represent the wild type strain Guy11 and triangles represent the Δ*cds1* null mutant. The colours indicate treatment where grey represents absence of HU and yellow represents presence of HU. Multivariate differences across peptide profiles were evaluated using a three-way PERMANOVA, testing the main effects and interactions of genotype (Δ*cds1* *versus* Guy11), treatment (+HU vs. -HU), and time point (1.5, 2, and 4h) ($p_{adj}<0.05$).

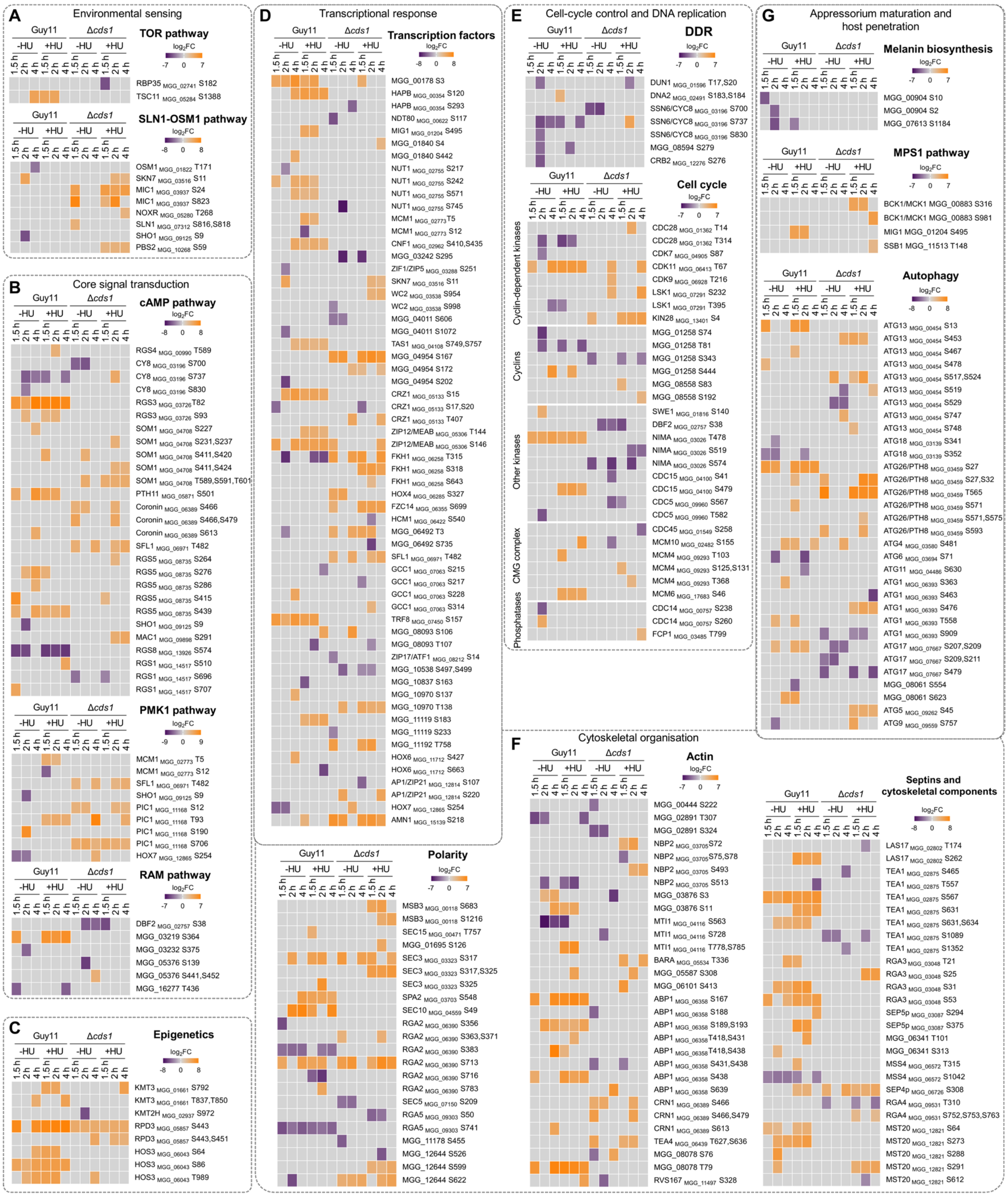


**Extended Data Fig. 5. Heatmap to show differentially phosphorylated phosphopeptides in Guy11 and *Δcds1* in the presence and absence of HU** associated with **A)** environmental sensing (TOR and SLN1-OSM1 pathways), **B)** core signal transduction (cAMP, PMK1 and RAM pathways, **C)** epigenetics, **D)** transcriptional response (transcription factors), **E)** cell-cycle control (DNA damage response and cell cycle), **F)** cytoskeletal organisation (polarity, actin, septins and cytoskeletal components), **G)** appressorium maturation and host penetration (melanin biosynthesis, MPS1 pathway and autophagy). Shading intensity from purple to orange represent the average phosphorylation abundance of each differential phosphopeptide, with grey indicating non-significant changes in the phosphorylation abundance. Differentially regulated phosphopeptides were determined using empirical Bayes moderated t tests (Limma) with Benjamini-Hochberg FDR; $p_{adj}<0.05$; $log_2FC<-1$; $log_2FC>1$; $n=2$ independent biological replicates.

| Gene ID | Gene name | Phosphorylation site | Blast2GO annotation | *M. oryzae* null mutant phenotype | Ref |
|---|---|---|---|---|---|
| MGG_00928 | SEC7 | T975 | Sec7 domain-containing protein | - | - |
| MGG_01393 | SKG3 | S866 | Serine threonine protein kinase | - | - |
| MGG_02443 | - | T10 | Centromere kinetochore protein | Appressorium formation, virulence | (Jeon et al., 2007) |
| MGG_02474 | GPF2 | S188 | C2h2 transcription factor | None | (Lu et al., 2014) |
| MGG_02757 | DBF2 | S38 | Serine threonine-protein kinase sid2 | Growth, conidiation, virulence | (Jeon et al., 2007) |
| MGG_03026 | NIMA | S574 | G2-specific protein kinase nim-1 | - | (Veneault-Fourrey et al., 2006) |
| MGG_03064 | - | T1259 | Rho1 guanine nucleotide exchange factor 1 | - | - |
| MGG_03714 | SPA14 | S208, S209 | Annexin anxc4 | - | (L. Zhang et al., 2020) |
| MGG_03741 | - | S441 | Hypothetical protein | Germination, conidiation, appressorium formation, virulence | (Jeon et al., 2007) |
| MGG_04185 | - | S705, S708, S714 | Heat repeat containing protein | - | - |
| MGG_04472 | - | S335, S343 | Tip elongation protein 1 | - | - |
| MGG_04863 | CAND2 | S522 | Cullin-associated nedd8-dissociated protein 2 | - | (Y. Zhang et al., 2024) |
| MGG_05133 | CRZ1 | S17, S20 | C2h2 type zinc finger domain-containing protein | Conidiation | (Choi et al., 2009) |
| MGG_05630 | - | S288 | Amp deaminase | - | - |
| MGG_05934 | - | T55 | Hypothetical protein | Appressorium formation, virulence | (Jeon et al., 2007) |
| MGG_06143 | NTE1 | S288, T292 | Lysophospholipase nte1 | - | - |
| MGG_07616 | SFC1 | S149 | Succinate fumarate mitochondrial transporter | - | - |
| MGG_07667 | ATG17 | S479 | Kinase activator | Virulence | (Kershaw & Talbot, 2009) |
| MGG_08071 | - | S40 | Dna polymerase delta catalytic subunit | - | - |
| MGG_10150 | PacC | S149 | Ph-response transcription factor pacc rim101 | Virulence | (Landraud et al., 2013) |
| MGG_10277 | ABCG11 | S144 | Brefeldin a resistance protein | - | (Dube et al., 2018) |
| MGG_11236 | - | S676 | Duf21 and cbs domain protein | - | - |
| MGG_11430 | - | T1202 | Wd repeat-containing protein | - | - |
| MGG_12118 | MST3 | S411, S414 | Mst3-like protein | - | - |
| MGG_12644 | - | S526 | Rho1 guanine nucleotide exchange factor 1 | - | (Kershaw et al., 2019) |
| MGG_12814 | AP1 | S107 | Transcription factor pap1 | Virulence | (Guo et al., 2011) |
| MGG_12832 | SNX41 | S509 | Sorting nexin-41 | Conidiation, virulence | (Deng et al., 2012) |
| MGG_14558 | SNT1 | S67 | DNA-binding protein snt1 | - | (Ding et al., 2010) |
| MGG_14563 | - | T53 | RNA-binding protein | - | - |
| MGG_16213 | MYO5 | S1114 | Myosin myo2 | Growth, conidiation, virulence | (Tang et al., 2018) |
| MGG_16445 | SPA11 | S474 | Hypothetical protein | - | (L. Zhang et al., 2020) |
| MGG_17877 | ORP1 | S541, S543 | Oxysterol-binding protein | Virulence | (Chen et al., 2022) |

**Extended Data Fig. 6. Cds1 putative targets identified under replication stress to arrest appressorium morphogenesis.** Table to show accession number, gene names, phosphorylation site, Blast2GO annotation, reported mutant phenotype and reference of each putative target protein whose phosphorylation depends on Cds1.

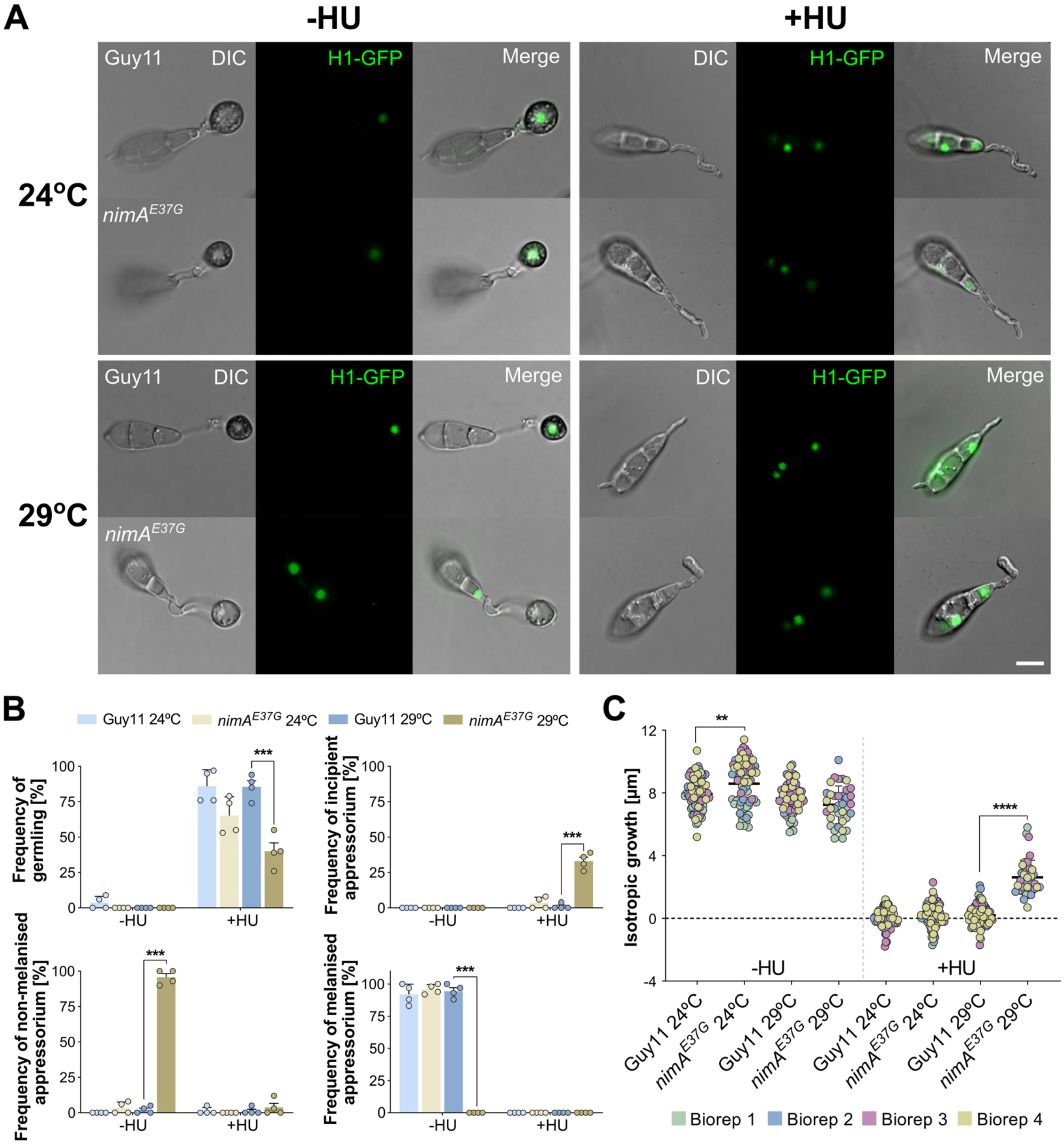


**Extended Data Fig. 7. Cds1 requires NimA to sustain polarised growth in the presence of DNA replication stress. A)** Micrographs at 24h to show the effect of inhibition of DNA replication by 200 mM HU on appressoria formation in Guy11 and *Guy11*:$NimA^{A37G}$ strains expressing H1-GFP (nuclear marker). Strains were incubated under permissive (24ºC) and semi-restrictive temperature (29ºC). Scale bar, 10 µm. **B)** Bar chart to show frequency of germlings, incipient appressorium, non-melanised appressorium and melanised appressorium in Guy11 and *Guy11:*$NimA^{A37G}$ strains in the presence or absence of 200mM HU, added at 1h and observed at 24h. Conidia were incubated at permissive (24ºC) and semi-restrictive (29ºC) temperature. Values represent the mean ± SD (n=3 bioreplicates; total structures=1237; Unpaired Student’s t test; ***$p<0.001$). **C)** Dot plot to show the isotropic growth degree (IGD) of Guy11 and *Guy11:*$NimA^{A37G}$ in the presence or absence of 200mM HU, added at 1h and observed at 24h. Conidia were incubated at permissive (24ºC) and semi-restrictive ($29^{o}C$) temperature. Individual data points correspond to single appressorial structures, with horizontal lines and error bars indicating the mean ± SD (n=3; total structures=559; Unpaired Student’s t test; $**p<0.01$; $****p<0.0001$).
